# Comparative genomics of extreme chromosomal rearrangements in *Microtus* voles

**DOI:** 10.64898/2026.12.14.774021

**Authors:** Jonathan J. Hughes, Louise D. Heitzmann, Alexander G. Ophir, Matthew B. Couger, Polly Campbell

## Abstract

Chromosomal rearrangements are often involved in the diversification of genomes and species. Why the rates of rearrangements are so variable between lineages remains an open question, but frequently invoked drivers include repetitive sequences and transposable elements. Large-scale genomic rearrangements, such as chromosome fusion and fission, are common in voles in the genus *Microtus.* This, together with a high rate of speciation, makes *Microtus* ideal for studying the causes and consequences of genome reorganization. Here, we analysed seven long-read genome assemblies for *Microtus* voles with diploid numbers ranging from 2*n* = 17/18 to 56. Six of these genomes are new to this study. We identified breakpoints involved in 40 fusions and characterized their structure and repeat content relative to syntenic unfused chromosome ends in related species. Long terminal repeat retrotransposons are prevalent in *Microtus* genomes relative to other mammals and are further enriched at fusion breakpoints, suggesting a role in chromosomal breakage. Despite high turnover in repeat content and structure between fusions and syntenic unfused chromosome ends, about one third of fusion breakpoints are shared between evolutionarily independent fusions in *Microtus*, and half of identified breakpoints are partially syntenic to known fragile sites in the human genome. Thus, fusion breakpoints in *Microtus* recur at sites with histories of repeated breakage in deeper evolutionary time. Finally, moderately higher expression of genes near fusion breakpoints as compared to orthologs in species without the focal fusion suggests a local impact of chromosomal rearrangements on genome function. Taken together, the results of this study implicate accumulated repetitive elements at conserved breakpoints in the rearrangement of *Microtus* chromosomes, and highlight *Microtus* as a compelling system for the study of structural evolution in mammalian genomes.

## INTRODUCTION

Changes in genome structure can have profound impacts on gene function and expression (Chiang et al. 2017; Kronenberg et al. 2018; Schloissnig et al. 2025), recombination (Morgan et al. 2017; Yoshida et al. 2023), nuclear architecture (Vara et al. 2021), and fertility (Searle and Hughes 2025). At the largest scale, chromosomal fusion and fission can dramatically alter the organization of a genome and promote speciation between populations with divergent karyotypes (Zhang et al. 2021; Berdan et al. 2024), either by disrupting meiosis and reducing hybrid fitness (White 1973; Searle 1993; Reifová et al. 2023) or by suppressing recombination and linking loci involved in reproductive isolation (Rieseberg 2001; Navarro and Barton 2003; Guerrero and Kirkpatrick 2014). It is therefore critical to understand what forces and features in a genome can generate structural variation and, in turn, species diversity.

In mammals, karyotypes – the number and organization of chromosomes – can be highly variable within and between species (White 1973; Pardo-Manuel de Villena and Sapienza 2001). Rates of karyotype evolution are often lineage specific and may be shaped by chromosome morphology (Pardo-Manuel de Villena and Sapienza 2001; Blackmon et al. 2019). Felidae (Wurster and Benirschke 1968; Bredemeyer et al. 2023) (cats) and pinnipeds (Árnason 1972; Beklemisheva et al. 2016; Beklemisheva et al. 2020) (seals) are both characterized by extremely stable karyotypes, with very few changes across tens of millions of years. In contrast, lineages such as Canidae (dogs) exhibit frequent and rapid changes in chromosome organization (Wurster and Benirschke 1968; Nash et al. 2002; Nie et al. 2012). In some clades of closely related species, including muntjacs (Hartmann and Scherthan 2004; Yin et al. 2021; Jehangir et al. 2023), tuco-tucos (Ruedas et al. 1993; Torgasheva et al. 2017), shrews (Zima et al. 1998), and pipistrelle bats (Lan et al. 2026), differences in karyotype can be particularly striking. These differences are typically the result of Robertsonian fusions (the joining of two acrocentric chromosomes at their centromeres to form a single metacentric), fission, and translocations between different chromosomes (King 1993). Previous work, particularly in house mice (Kalitsis et al. 2006; Cazaux et al. 2013; Garagna et al. 2014) and muntjacs (Hartmann and Scherthan 2004; Tsipouri et al. 2008; Yin et al. 2021), indicates that such fusions may be facilitated by illegitimate recombination between specific homologous repeat structures. Whether such repetitive structures are a requirement for rapid chromosomal fusions, and the evolutionary consequences of these rearrangements, remain open questions.

Here, we examine variation in genome organization, repetitive sequences, and patterns underlying chromosome fusions in *Microtus* voles, a lineage that is particularly well suited to studies on the mechanisms and consequences of karyotype evolution*. Microtus* species are very similar in morphology and habitat and have been the subject of recurrent taxonomic revision (reviewed by Withnell and Scarpetta 2024). The Mammal Diversity Database (v2.3) identifies 60 species (but see Withnell and Scarpetta 2024; Abramson et al. 2025), which makes *Microtus* one of the most speciose genera of rodents (Kryštufek and Shenbrot 2022; Burgin et al. 2025; Upham et al. 2025). Karyotypes are highly diverse across the genus, with some cryptic species only being distinguishable by differences in chromosome organization (Frisman et al. 2009). Accordingly, *Microtus* voles, particularly Eurasian species, have been the subject of a wealth of cytological study (Modi 1987a; Burgos et al. 1988; Mazurok et al. 2001; Modi et al. 2003; Lemskaya et al. 2010). Both G-banding studies (Modi 1987a; Burgos et al. 1988; Mazurok et al. 2001) and comparative chromosome painting (Li et al. 2006; Sitnikova et al. 2007; Lemskaya et al. 2010) on small numbers of species indicate broad conservation of large syntenic regions with variation driven by fission and Robertsonian fusions. Because rates of fusion and fission are highly variable between lineages, cladistic analysis of chromosomal rearrangements conflicts with relationships based on molecular data (Lemskaya et al. 2010).

Building on decades of cytology, we present the first comparative genomic analysis of chromosomally diverse *Microtus* voles, focusing on a clade with diploid numbers (2*n*) that span the range of the genus, 2*n* = 17/18 to 56. We use high-quality long-read genome assemblies for seven closely related species, of which six are new to this study (Fig. 1), to reconstruct autosomal rearrangements between species and characterize regions involved in fusions. For a set of 40 well-supported breakpoints, we quantify the prevalence of Robertsonian fusions and other types of rearrangements, catalog repetitive sequences in each genome and test for enrichment in fusions, test for evidence of independent reuse of breakpoints, and use multi-tissue transcriptome data to test for local effects of fusions on gene expression. The results of these analyses advance understanding of the evolution of chromosome-scale mutations and the consequences of fusions for transposable element distributions and gene expression.

**Figure 1.**
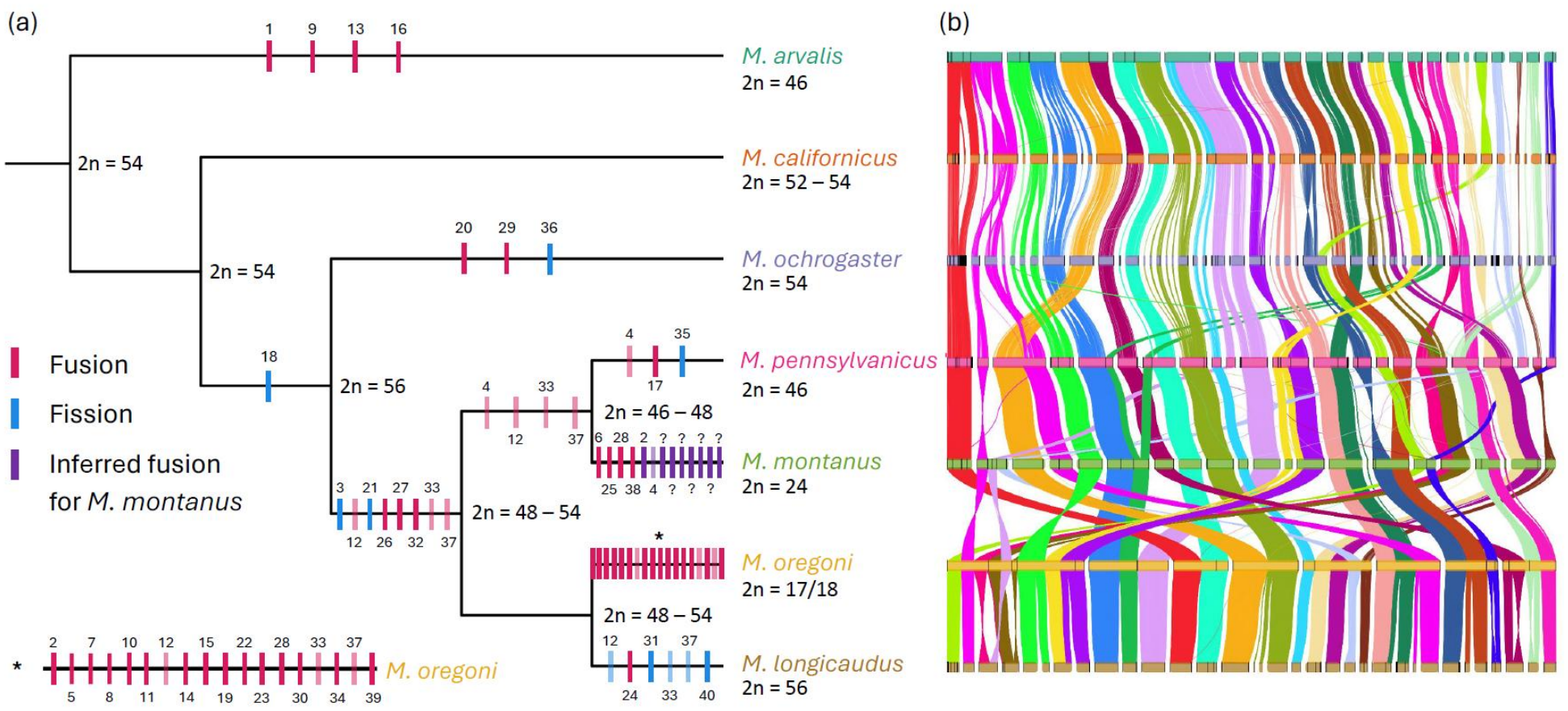
Chromosome rearrangements and genome synteny between seven species of *Microtus* voles. a) Cladogram of focal *Microtus* species showing changes in diploid number (2n) and fusions and fissions (coloured bars on branches) as inferred by parsimony using syntenic regions to represent whole chromosomes. Solid bars indicate characters with a single most parsimonious placement; transparent bars indicate characters with multiple, equally parsimonious placements. Fusions, where two syntenic regions join, are coloured red while fissions, the splitting of a single syntenic region, are coloured blue. Purple bars indicate fusion events that we infer must have taken place given the known 2n (24) of *M. montanus,* but which cannot be identified with confidence in our genome assembly. Numbers above and below state changes correspond to characters in the character matrix (Supp. Table 4), shown in inset for *M. oregoni*; question marks indicate that the genomic location of an inferred fusion is unknown. b) Ribbon plot showing regions of genomic synteny based on whole-genome alignments between species. Ribbon colours correspond to the *M. arvalis* karyotype: five large metacentric autosomes (ten colours, two for each metacentric arm), and seventeen smaller autosomes of variable morphology (seventeen colours, one for each remaining autosome). Black bars on scaffolds indicate telomeres. Chromosome colours correspond to species in the cladogram.

## RESULTS AND DISCUSSION

### Six new high quality long-read vole genome assemblies

We assembled and annotated six new *Microtus* genomes: *M. arvalis*, *M. ochrogaster*, *M. pennsylvanicus*, *M. montanus*, *M. oregoni*, and *M. longicaudus*. Each genome is highly contiguous across non-genic and genic intervals (BUSCO Completeness, Rodentia > 99.6%), with a majority of chromosomes assembled telomere-to-telomere, including a 516 Mb autosome for *M. oregoni* (Table 1, Supp. Fig. 1). We also generated Nanopore Ultralong reads for *M. californicus* and used these to reassemble the existing long-read genome (Kozak et al. 2025). For species with existing genomes, three of these assemblies (*M. arvalis*, *M. montanus*, *M. oregoni*) represent substantial improvements in quality in terms of the number (63 – 750) and N50 (76.5 – 246 Mb) of scaffolds (Supp. Table 1; Couger et al. 2021; Duckett et al. 2021; Gouy et al. 2024). Our *M. ochrogaster* and *M. pennsylvanicus* assemblies are comparable in contiguity and completeness to recently published long read genomes (Abuelanin et al. 2026), and to the Vertebrate Genomes Project’s *M. pennsylvanicus* genome (GCA_037038515.1) (Supp. Table 1). Ours is the first assembly for *M. longicaudus*. Collectively, these assemblies provide a valuable resource for studies of structural evolution in a rapidly evolving lineage.

**Table 1.**
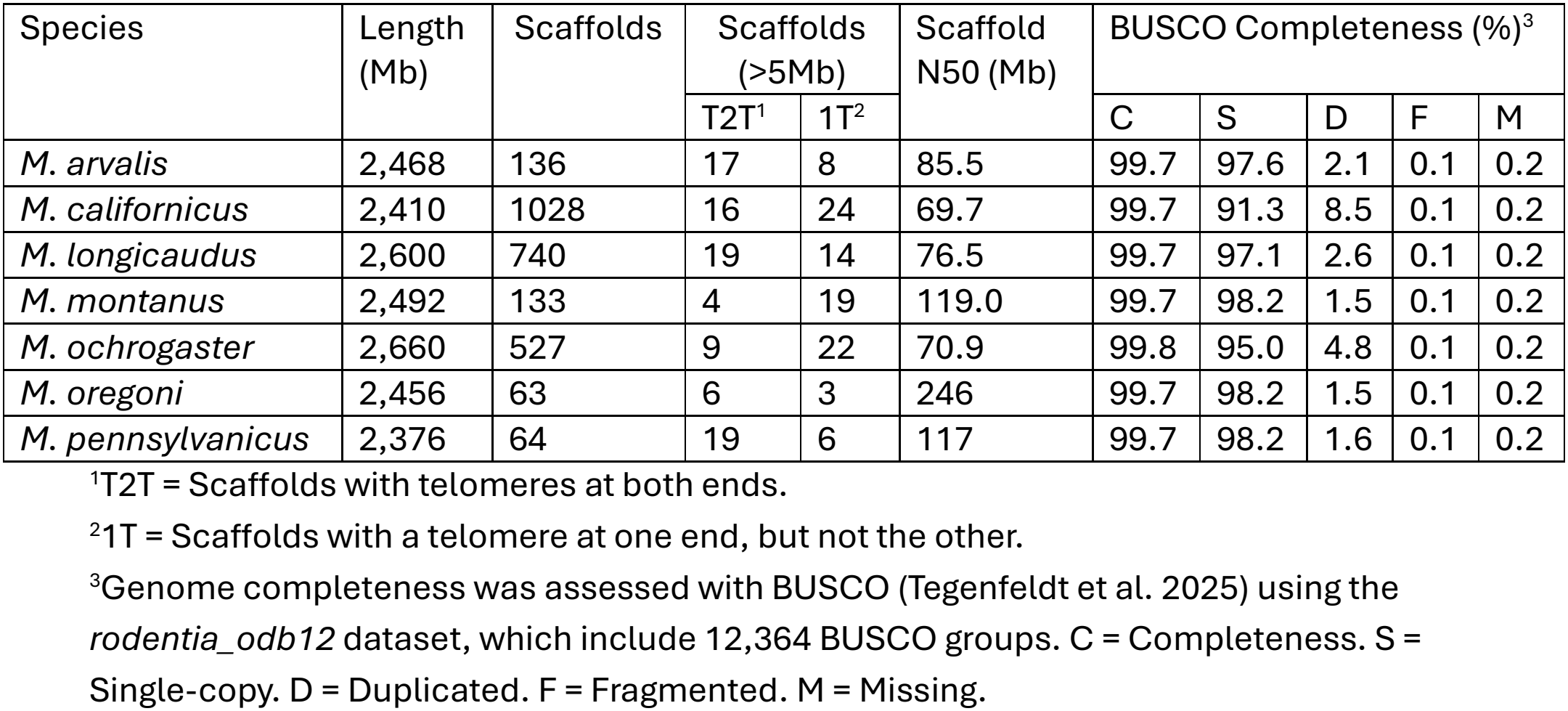
Genome assembly statistics for seven *Microtus* genomes.

### Phylogenomic analysis of chromosome rearrangements in *Microtus* reveals highly variable rates of fusion and fission across lineages

To provide a framework for downstream analyses of chromosome rearrangements and repeat composition in focal genomes, we used 2,717 ultraconserved elements to infer the maximum likelihood phylogeny for fifteen Arvicoline rodents (Supp. Table 2). We recovered the American/Eurasian split within *Microtus*, and *Alexandromys* as sister to *Microtus* (Barbosa et al. 2018; Withnell and Scarpetta 2024) (Supp. Fig. 2). We then collapsed branches on this tree, retaining the seven focal *Microtus* species with long-read assemblies: six North American endemics and *M. arvalis* from Eurasia (Fig. 1a).

We used pairwise whole-genome alignments to analyse large-scale chromosome rearrangements and patterns of synteny (Fig. 1b). We found that synteny between all seven focal species is highly conserved, and patterns of synteny across species (Fig. 1b) suggest that much of the karyotype variation in *Microtus* is driven by chromosome fusions with fewer fissions. Specifically, we inferred a minimum of 34 distinct fusions (dark red bars in Fig. 1a) and 6 fissions (dark blue bars in Fig. 1a). Parsimony-based inference of the distribution of fissions and fusions on the species tree indicated high variation in rates of interchromosomal rearrangement. Fissions and fusions were uncommon until the split between *M. ochrogaster* and its sister *Microtus* species, with evidence for accelerated rates of fusion in both *M. montanus* and *M. oregoni*. Our phylogenetic (Fig. 1a) and sequence-based (see below) analyses, together with prior karyotype studies (Modi 1987a; Modi 1987b), indicate that most fusions in these lineages are derived. Despite the high rate of fusion in *M. oregoni* and *M. montanus*, we found only six large (>0.2Mb) inversions in *M. oregoni* relative to sister species, *M. longicaudus*, and no large inversions in *M. montanus* relative to *M. pennsylvanicus*. In contrast, we identified large inversions in 21 out of 27 autosomal syntenic regions between *M. arvalis* and the six North American species. Extensive reshuffling in syntenic regions was previously documented cytologically in some *Microtus* species, including *M. arvalis* (Romanenko et al. 2017). Adding the recently released assembly for a second Eurasian species (*M. agrestis*; GCA_987114375.1) to the alignment suggests that the majority of these inversions occurred in the North American clade (Supp. Fig. 3).

### Identification of fusion breakpoints

To study the structural and sequence-based properties of fusions, we identified a set of well-supported fusion breakpoints. We compared each one-to-one whole-genome alignment and took the breakpoint to be the centre of the smallest gap in alignments between scaffolds in species with and without a given fusion. We then extracted 1 Mb of sequence on each side to generate a set of 2 Mb fusion points and further narrowed down breakpoint location using gene synteny (see Methods). To avoid confounding incompletely assembled chromosomes with breakpoints, we only retained fusions that could be supported by the presence of telomeres. Specifically, fusion breakpoints were considered well-supported if the scaffolds to which the region aligned in other genomes had telomeres at the adjoining ends. Using these criteria, we identified 40 well-supported fusion breakpoints that were used in all downstream analyses (Supp. Table 3). These represent 27 of the inferred fusion events in our phylogenetic analysis of chromosomal rearrangements (Fig. 1a). The number of well-supported fusions identified using synteny differs from the number plotted on the phylogeny because 1) each well-supported fusion is plotted once on the tree but eight fusion breakpoints were homologous in two or more species and were counted separately in the synteny-based dataset, and 2) some fusions were excluded from the synteny-based dataset because we could not confidently identify the breakpoints.

### Interchromosomal rearrangements are the product of multiple fusion types with diverse patterns of organization

A wide array of chromosomal rearrangements have been implicated in generating the karyotypic diversity of *Microtus* voles and other arvicoline rodents, including fusions, fissions, inversions, and centromeric shifts (Modi 1987a; Giagia-Athanasopoulou et al. 1995; Mazurok et al. 2001; Li et al. 2006; Lemskaya et al. 2010; Romanenko et al. 2017; Romanenko et al. 2018; Rovatsos et al. 2021). We focus on the three broad categories of chromosome fusion that are prevalent in our well-supported fusion breakpoints dataset: Robertsonian, tandem, and telomeric. Robertsonian (Rb) fusions occur when the centromeres of two acrocentric chromosomes fuse to form a single metacentric, with the fusion facilitated by the repair of double stranded breaks within satellite sequences (Gerton 2024). These breaks can form within both centromeres, near the centromeres on the p-arms of each chromosome, or with one p-arm and one q-arm break (White 1973). As such, Rb fusions are identifiable by proximity to centromeric satellite sequences at the ends of syntenic, unfused chromosomes in closely related species and, in most cases, within the fusion. However, centromere inactivation post-fusion can reduce or eliminate this signal on the fused chromosome. Telomeres are expected to be lost from Rb fusions, although this is not always the case (Ruiz-Herrera et al. 2008; Colomina et al. 2017), and some amount of sequence is typically lost during or after a fusion (White 1973; Chaves et al. 2003; Zhdanova et al. 2005; Cappelletti et al. 2022; Gerton 2024).

Tandem fusions occur between a telomere on one chromosome and a centromere on another. Therefore, the fusion should contain centromeric satellite interspersed with telomeric sequence, as has been observed in species of muntjac (Scherthan 1990; Hartmann and Scherthan 2004) and some arvicoline rodents (Rovatsos et al. 2011). Finally, telomeric fusions involve only telomeres and no centromere. These should plainly manifest as interstitial telomeric repeats, which are suggested to be a common feature of X chromosomes in *Microtus* (Dumont et al. 2018). Importantly, both tandem and telomeric fusions result in a chromosome with two separate centromeres. As this would lead to malsegregation, one of the centromeres is expected to be deactivated and decay, potentially leaving a small region of degraded satellite repeats on the chromosome.

We aimed to classify our 40 well-supported fusion breakpoints by comparing a 2.5 Mb interval on each side of the putative breakpoint (5 Mb total) to the syntenic ends of unfused chromosomes in a related species (Supp. Table 3). To visually evaluate fusion-associated repetitive structure, we produced sequence identity heatmaps for each fusion-containing interval and the unfused chromosome ends in the close relative. Based on these criteria, the majority of examined fusions appear to be Robertsonian (14/40), followed by telomeric (10/40), and tandem (8/40) (Table 2).

**Table 2.** Counts for each type of well-supported fusion in *Microtus* genomes.

| **Species** |  | **Fusion Type** |  |  |  |
|  | **Robertsonian** | **Tandem** | **Telomeric** | **Unclassified** | **TOTAL** |
|---|---|---|---|---|---|
| ***M. arvalis*** | 2 | 1 | 0 | 2 | 5 |
| ***M. californicus*** | 1 | 0 | 0 | 0 | 1 |
| ***M. ochrogaster*** | 0 | 2 | 0 | 0 | 2 |
| ***M. pennsylvanicus*** | 5 | 1 | 1 | 0 | 7 |
| ***M. montanus*** | 4 | 1 | 3 | 0 | 8 |
| ***M. oregoni*** | 2 | 1 | 6 | 6 | 15 |
| ***M. longicaudus*** | 0 | 2 | 0 | 0 | 2 |
| **ALL** | 14 | 8 | 10 | 8 | 40 |

DNA loss is a common feature of fusions (Garagna et al. 1995; Lysak et al. 2006; Wang and Baumann 2008; Burssed et al. 2022) and is expected in the process of Rb fusion formation (Garagna et al. 1995; Slijepcevic 1998; Castiglia et al. 2006; Ruiz-Herrera et al. 2008; Gauthier et al. 2010), though telomere inactivation may prevent loss of DNA (Slijepcevic 1998; Ruiz-Herrera et al. 2008). Therefore, we used whole-genome alignments to estimate the number of base pairs that were missing at a fusion point relative to the syntenic unfused ends, and tested for differences in sequence loss among fusion types (Supp. Table 3, Supp. Fig. 4). We found some sequence loss in all fusions, but length of the lost interval differed by more than two orders of magnitude (6 Kb – 4.2 Mb; Supp. Table 3). A significant effect of fusion type on base pairs lost (ANOVA: F_2_ = 5.15, p = 0.01) was driven by reduced sequence loss in telomeric relative to Rb and tandem fusions (Tukey’s HSD: telomeric-Rb, t = −1441254.30, p.adj = 0.0175; telomeric-tandem, t = −1478848.88, p.adj = 0.0357) with no difference between Rb and tandem (p.adj = 0.9971) (Supp. Fig. 4). This result suggests that the stabilization of centromere-associated fusions often involves substantial deletions, possibly due to the high cost of supernumerary centromeres, or post-fusion loss and turnover of satellite sequences (Chaves et al. 2001; Escudeiro et al. 2021).

Eight of 40 fusions could not be confidently classified due to absence of informative centromeric or telomeric repeats and/or complex rearrangements relative to species lacking the fusion. Six of these unclassified fusions were derived fusions in *M. oregoni*. One of the unclassified *M. oregoni* fusions was ambiguous on account of ∼10 Mb of additional sequence at the end of one *M. longicaudus* scaffold. The other five ambiguous fusions could not be classified due to six large (>0.2 Mb) inversions involving the fusion breakpoint (Fig. 1B; Supp. Table 3). Using *M. montanus* as an outgroup, we inferred that three of these inversions occurred in *M. oregoni* and two occurred in *M. longicaudus*. The origin of the last inversion could not be identified.

Additionally, *M. oregoni* showed a surprising lack of candidate centromeres at fusions, even in instances where there were large and complex repeat structures at the syntenic ends of chromosomes in close relatives (Fig. 2a). Most fusions in *M. oregoni* instead appear telomeric when compared to chromosomes in *M. longicaudus* (Fig. 2b). This is surprising as cytological work in arvicolids suggests Rb and tandem fusions are the most abundant form of chromosomal rearrangements, with no telomeric fusions identified in a comprehensive analysis of *Microtus* karyotypes (Modi 1987a). However, C-banding suggests that centromeres are extremely small in *M. oregoni* (Modi 1987b). Therefore, it may be that small centromeres associated with some *M. oregoni* fusions were not detected in our analysis. We also note that undetected rearrangements such as centromere repositioning, which Modi (1987a) identified as the third most common chromosomal rearrangement in arvicolids, could confound accurate classification of fusion types. This caveat is especially relevant to *M. oregoni*, in which successive fusions could have led to repeated instances of single chromosomes with multiple centromeres, resulting in strong selection to inactivate all but one.

**Figure 2.**
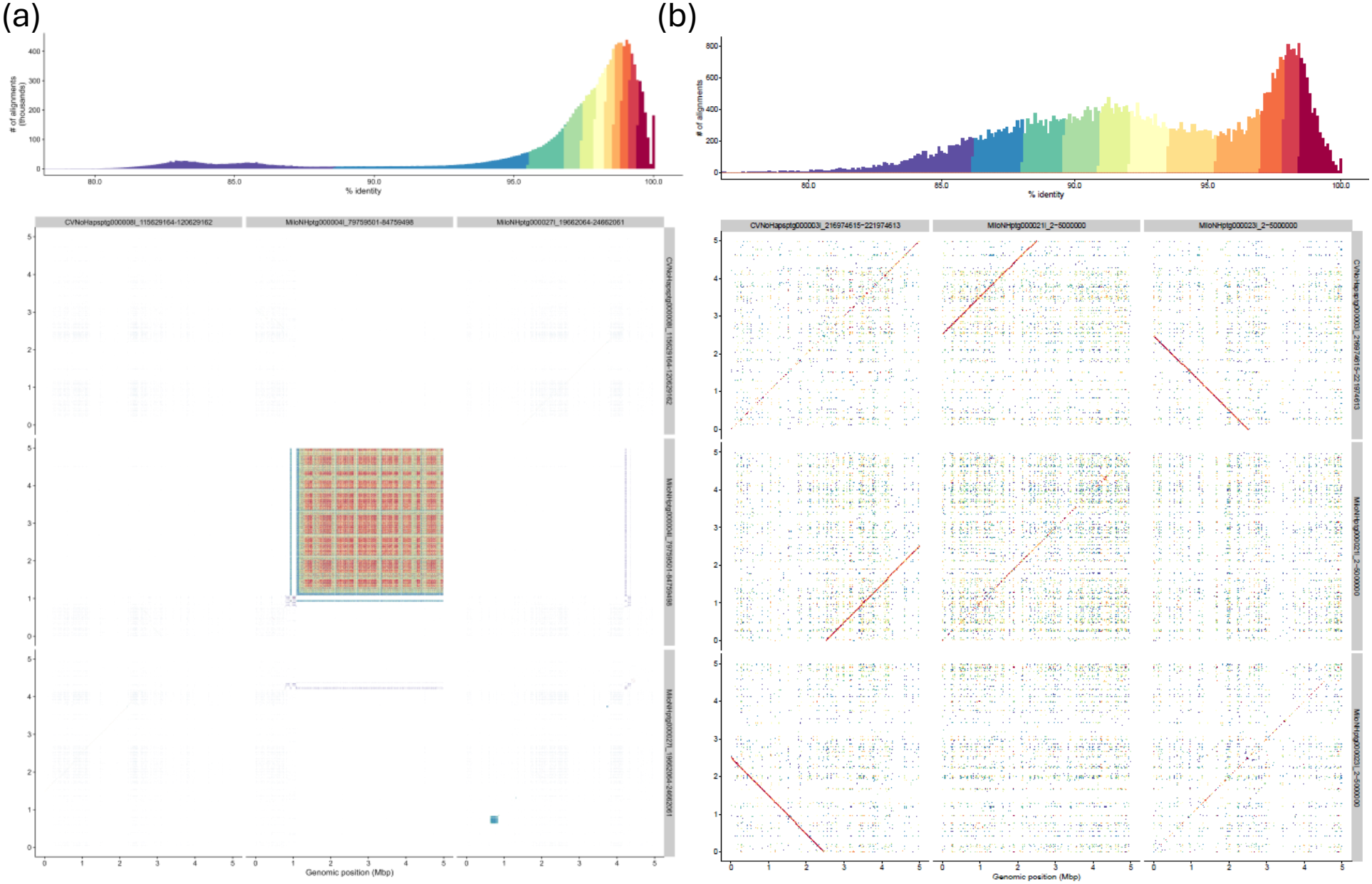
Pairwise StainedGlass dotplots of a chromosome fusion in *M. oregoni* against unfused, syntenic chromosomes from *M. longicaudus*. 5 Mb of sequence aligned from each chromosome. Sequence synteny between the *M. longicaudus* chromosomes and the fusion in *M. oregoni* is visible as a diagonal line. a) Well-supported Robertsonian fusion on *M. oregoni* scaffold ptg000008l plotted against the ends of syntenic and unfused chromosomes in *M. longicaudus*. Each region has distinct repeat distributions, with no large repeat structures on the *M. oregoni* scaffold, an extremely large repeat structure – and probable centromere – on one *M. longicaudus* scaffold, and a smaller repeat structure on the other that has a similar sequence to the probable centromere. b) Well-supported telomeric fusion on *M. oregoni* scaffold ptg000003l plotted against the ends of syntenic and unfused chromosomes in *M. longicaudus*. While clear synteny between the sequences is visible, there are no large repeat structures to indicate possible centromeres. Small telomeres are present at the ends of the *M. longicaudus* sequences.

The challenge of finding fusion-associated repeat structures in *M. oregoni* motivated us to search all fusions for evidence of inactivated (“ghost”) centromeres. To do so, we visualized sequence identity between fusions lacking large repetitive structures, and centromere-like repeats on other chromosomes/scaffolds in the same species. Using this approach we identified nine fusions with putative ghost centromeres (Table 3), characterized by short fragments of sequence with high identity to centromere-like repeat structures elsewhere in the genome.

**Table 3.**
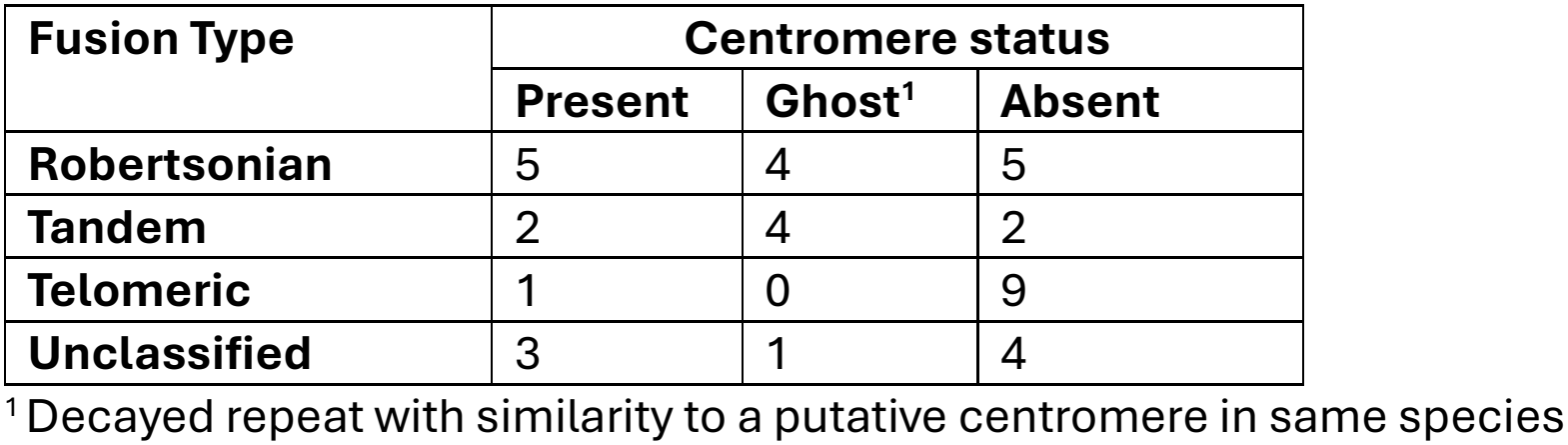
Presence, absence, or decay of putative centromeres in different types of fusions.

| **Fusion Type** | **Centromere status** |  |  |
|  | **Present** | **Ghost<sup>1</sup>** | **Absent** |
|---|---|---|---|
| **Robertsonian** | 5 | 4 | 5 |
| **Tandem** | 2 | 4 | 2 |
| **Telomeric** | 1 | 0 | 9 |
| **Unclassified** | 3 | 1 | 4 |

<sup>1</sup> Decayed repeat with similarity to a putative centromere in same species

Finally, we found instances in which large repeat structures associated with a fusion in one species and the unfused chromosome ends in a relative were unrelated to one another based on local sequence alignment. For example, three fusions in *M. arvalis* have a candidate centromere that bears limited to no similarity to the two syntenic candidates in *M. californicus* (Supp. Fig. 5). Likewise, an Rb fusion that is homologous between *M. arvalis* and *M. californicus* contains 979 telomeric motif (TTAGGG) copies in *M. arvalis* and 51,841 copies in *M. californicus*. Together, these results highlight the rapid rate at which centromeres and other fusion-associated repeats evolve in *Microtus,* which likely contributes to high karyotype diversity across the genus.

### LTRs are unusually abundant in *Microtus* and are overrepresented in fusions

We next sought to identify unifying features of well-supported fusions that could elucidate the mechanistic basis of chromosomal breaks that resolve as fusions. Several types of repetitive sequences and structures have been associated with breakpoints and the promotion of chromosomal rearrangements, potentially by permitting illegitimate recombination between copies on non-homologous chromosomes. These include transposable elements (TEs) (Lim and Simmons 1994; Gray 2000; Fouché et al. 2026; Griem-Krey et al. 2026), segmental duplications (Samonte and Eichler 2002; Murphy et al. 2005), and rRNA gene clusters (Cazaux et al. 2011). For example, recent work in beetles suggests that TEs are involved in the reorganization of satellite repeats and associated reductions in diploid number (Rico-Porras et al. 2025). As described above, multiple fusion types are prevalent in *Microtus* and fusion-adjacent regions can differ markedly in repeat organization and sequence identity. However, examination of fusion points in StainedGlass (Vollger et al. 2022) plots revealed that many contain abundant repetitive sequences that share sequence identity across species, some of which are integrated into candidate centromeres. We therefore generated a comprehensive catalogue of repeats for all seven genomes (see Methods, Supp. Fig. 6) and compared repeat content in 2 Mb windows spanning fusion breakpoints with randomly selected 2 Mb windows not associated with fusion sites, and with the genome-wide average.

Across species, fusions were enriched for interspersed repeats (Fig. 3A. ANOVA: F_2,112_ = 36.53, p = 6.12 x 10^−13^. Tukey’s HSD for Fusion-Genome: t = 10.81, p.adj = 0.008). This effect was driven by long terminal repeat (LTR) retrotransposons. When we separated interspersed repeats into SINEs, LINEs, LTRs, Satellites, and Segmental Duplications (Fig. 3B-F), only LTRs were significantly enriched in fusions (ANOVA: F_2,112_ = 28.26, p = 1.16 x 10^−10^) compared to the whole genome (Tukey’s HSD: t = 4.85, p.adj = 0.01) and to random 2 Mb windows (Tukey’s HSD: t = 5.91, p.adj = 0). In addition to this clade-wide pattern, LTRs were significantly enriched at fusion sites for the two species with the most fusions, *M. oregoni* (ANOVA: F_2,23_ = 11.18, p = 0.04 x 10^−2^. Tukey’s HSD for Fusion-Random: t = 6.17, p.adj = 0.03 x 10^−2^) and *M. montanus* (ANOVA: F_2,16_ = 4.67, p = 0.03. Tukey’s HSD for Fusion-Random: t = 6.04, p.adj = 0.02). Segmental duplications have been implicated in chromosomal rearrangements in other mammals (Samonte and Eichler 2002; Armengol et al. 2005; Gozashti et al. 2025) but were not significantly enriched in *Microtus* fusions. Satellites were uniquely enriched in *M. arvalis* fusions and in the single fusion in *M. californicus* (Fig. 3E).

**Figure 3.**
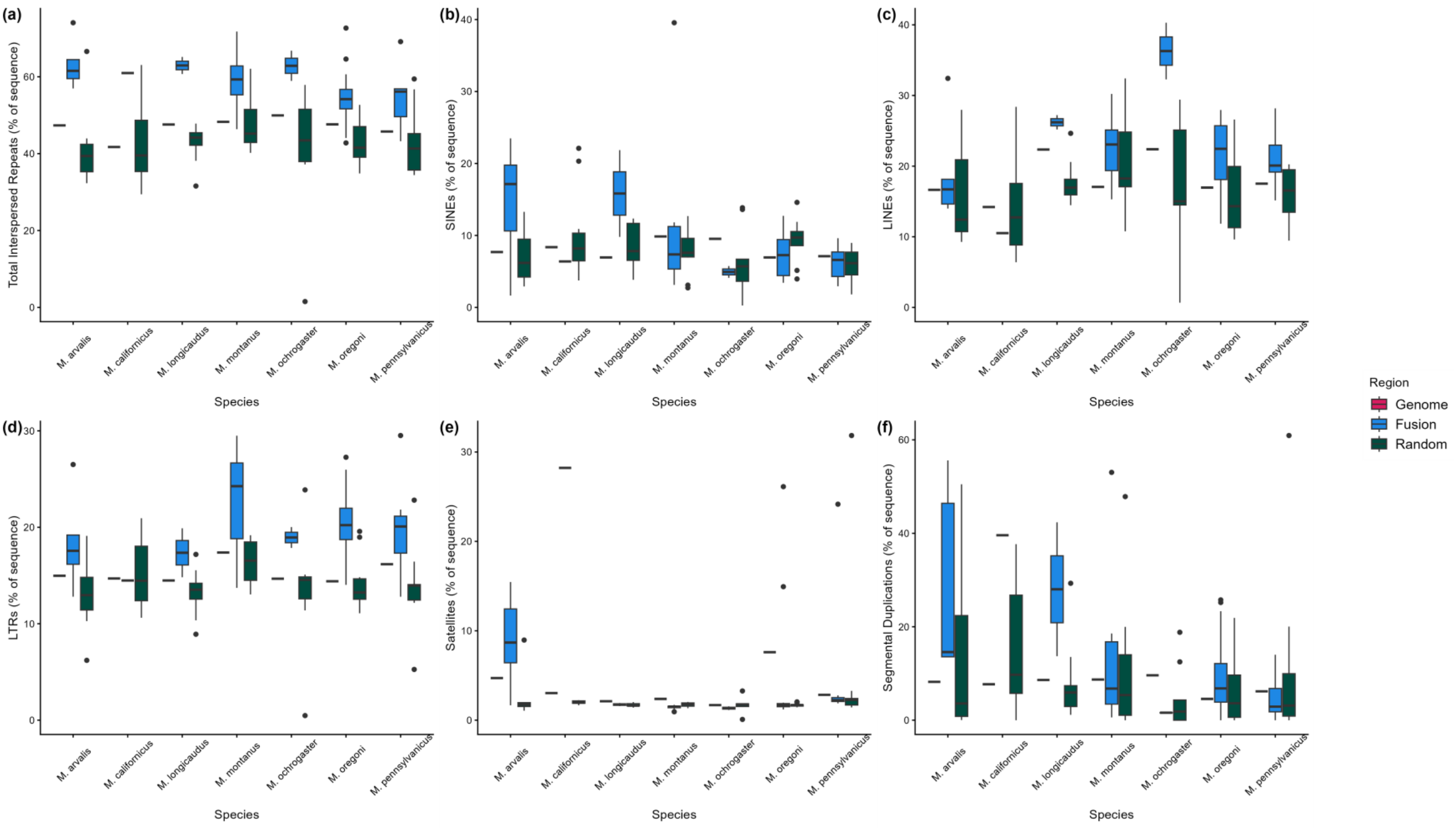
Repeat composition in fusion points compared to the rest of the genome. Boxplots showing differences in repeat (a-e) and segmental duplication (f) composition in focal *Microtus* species between the genome-wide average (leftmost black bar), 2 Mb windows centred on fusion points (blue, n=1-15/species), and randomly selected 2 Mb windows (green, n=10/species). Boxes span the 25^th^ to 75^th^ percentiles, with median values in a solid line. Lines indicate largest values within 1.5 times the interquartile range. Dots are individual outliers beyond this limit.

Notably, LTRs take up a much higher percentage of the genome in *Microtus* species (mean 16.32%, range 14.40% - 22.38%) than is typical for mammals (mean 7.8%, range 2.0% - 17.8%) (Osmanski et al. 2023). The consistent enrichment of LTRs at fusion sites against an already high genomic background strongly suggests a causal role in the formation of chromosomal breakpoints in *Microtus*. However, fusions might also provide a permissive environment for LTR accumulation. To evaluate these non-mutually exclusive alternatives, we aligned paired LTRs from six fusion breakpoints that were inherited from a common ancestor by two or more species and compared within-species sequence divergence for each LTR pair. Similar divergence across species for a given shared fusion would be consistent with LTR insertion concurrent with fusion formation. Instead, we found highly heterogeneous levels of LTR divergence, both across species that share a fusion and within species across fusions (Fig. 4; see Supp. Fig. 7 for the distribution of LTR divergence across all fusion breakpoints). This pattern suggests that the majority of LTR insertions occur post-fusion and that the rate of LTR accumulation is independent of fusion age and species identity. To assess whether single LTR insertions could explain initial chromosomal breakage, we compared the single highest values of LTR divergence between species with shared fusion breakpoints. These values were no more similar within homologous fusions than across independent fusions (PERMANOVA: *F*_5,13_ = 0.083, p = 0.99). Thus, with the important caveat that gene conversion among LTRs can erase informative patterns of divergence (Trombetta et al. 2016; Jedlicka et al. 2020), we find no direct evidence that LTR insertions caused the fusion breakpoints in our dataset.

**Figure 4.**
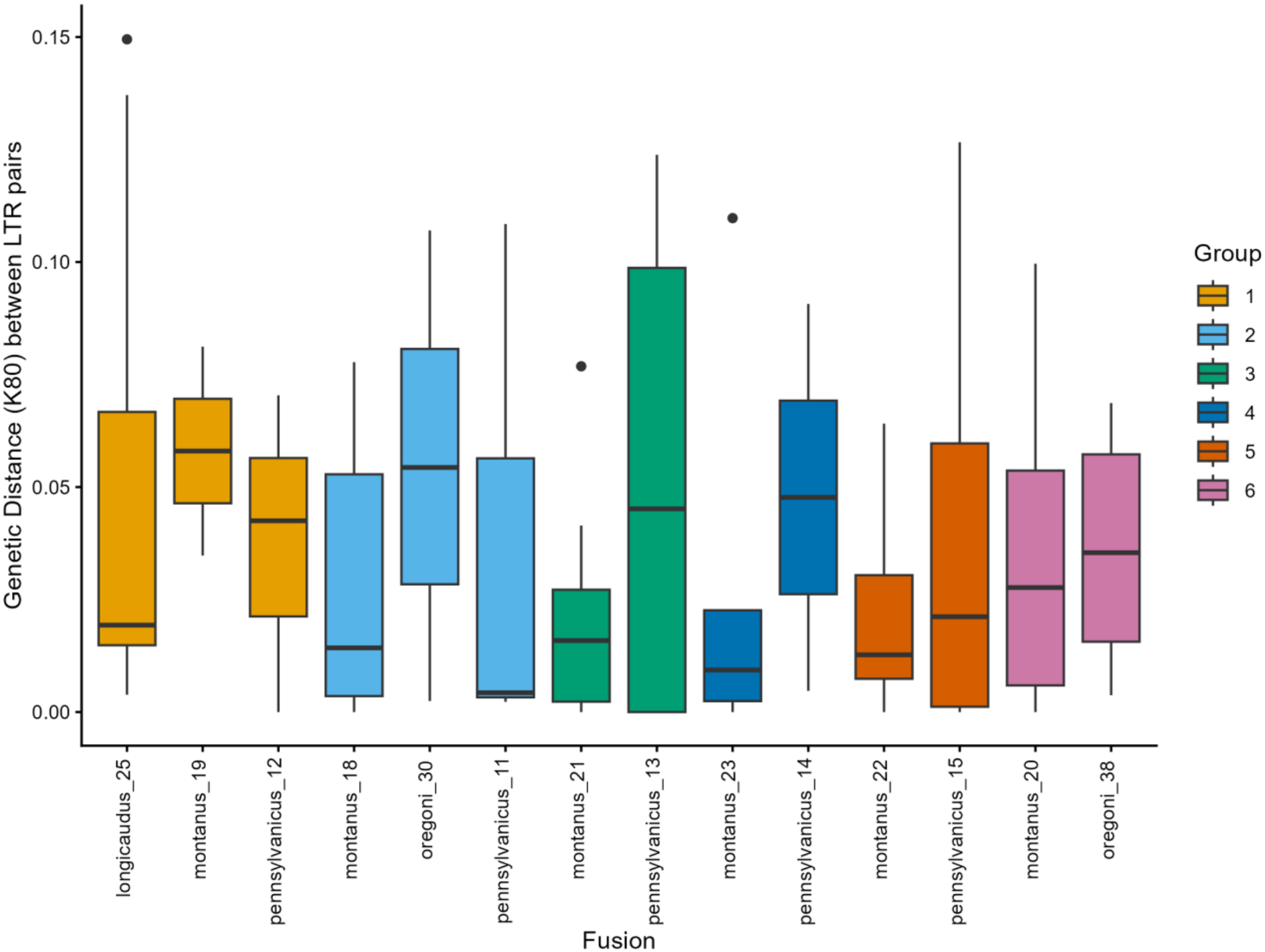
Genetic distance (Kimura-80) between ends of LTR pairs in homologous fusions. Each colour represents a group of homologous fusions. The species and the Fusion ID (see Supp. Table 3) are listed on the X axis. LTR pairs were identified from the LTR_FINDER outputs generated by the Earl Grey (v7.0.1) (Baril et al. 2024) TE annotation pipeline.

### Fusions are not equally distributed among chromosomes

There is substantial evidence that the distribution of chromosome-scale breakpoints and rearrangements is non-random in mammalian genomes (Bailey and Eichler 2006; Liu et al. 2009; Sultana et al. 2017; Platt et al. 2018) and that some of these “fragile sites” have seen extensive reuse throughout mammalian evolution (Bailey et al. 2004; Ruiz-Herrera et al. 2006; Kemkemer et al. 2009). However, few studies have explored this phenomenon with the resolution provided by long-read data (Damas et al. 2022; Liu and Zhou 2025). To evaluate the representation of specific chromosomes and breakpoints in our set of fusions, we used the house mouse (*Mus musculus*) reference genome (GRCm39) to compare breakpoint position across syntenic intervals on *Microtus* chromosomes. We used a combination of sequence- and gene-based synteny to count the number of times each mouse chromosome was independently involved in a fusion in *Microtus*, and identify the approximate position of each breakpoint. Fusions were inferred to share common ancestry within *Microtus* if they involved the same two mouse chromosomes at the same two breakpoints, and were otherwise treated as independent. This assumes that each pairing of syntenic regions is caused by a fusion and not, for example, whole-arm reciprocal translocation (WART). We cannot rule out WARTs in *M. montanus* due to incomplete assembly of some metacentrics in this species’ genome but we consider this type of chromosome rearrangement less likely given its absence in other species studied here (Fig. 1b), and in cytological studies of *Microtus* (Modi 1987a).

All *M. musculus* autosomes except chromosome 19 were syntenic to at least one fusion in *Microtus,* corresponding to 45 separate breakpoint-syntenic intervals in *M. musculus*. Thirty-one of these intervals in the mouse genome were syntenic to a single *Microtus* fusion, 10 were syntenic to two independent fusions, three were syntenic to three independent fusions, and one was syntenic to four independent fusions (Fig. 5, Supp. Fig. 8a-b). On mouse chromosome 7, two breakpoint-syntenic intervals <0.1 Mb apart were each involved in a pair of independent fusions shared between *M. oregoni* and *M. montanus*, and between *M. oregoni* and *M. pennsylvanicus* (Supp Fig. 7c). Overall, our comparisons to mouse chromosomes demonstrate that >30% of identified breakpoints involve independent reuse of the same genomic interval on short evolutionary timescales.

**Figure 5.**
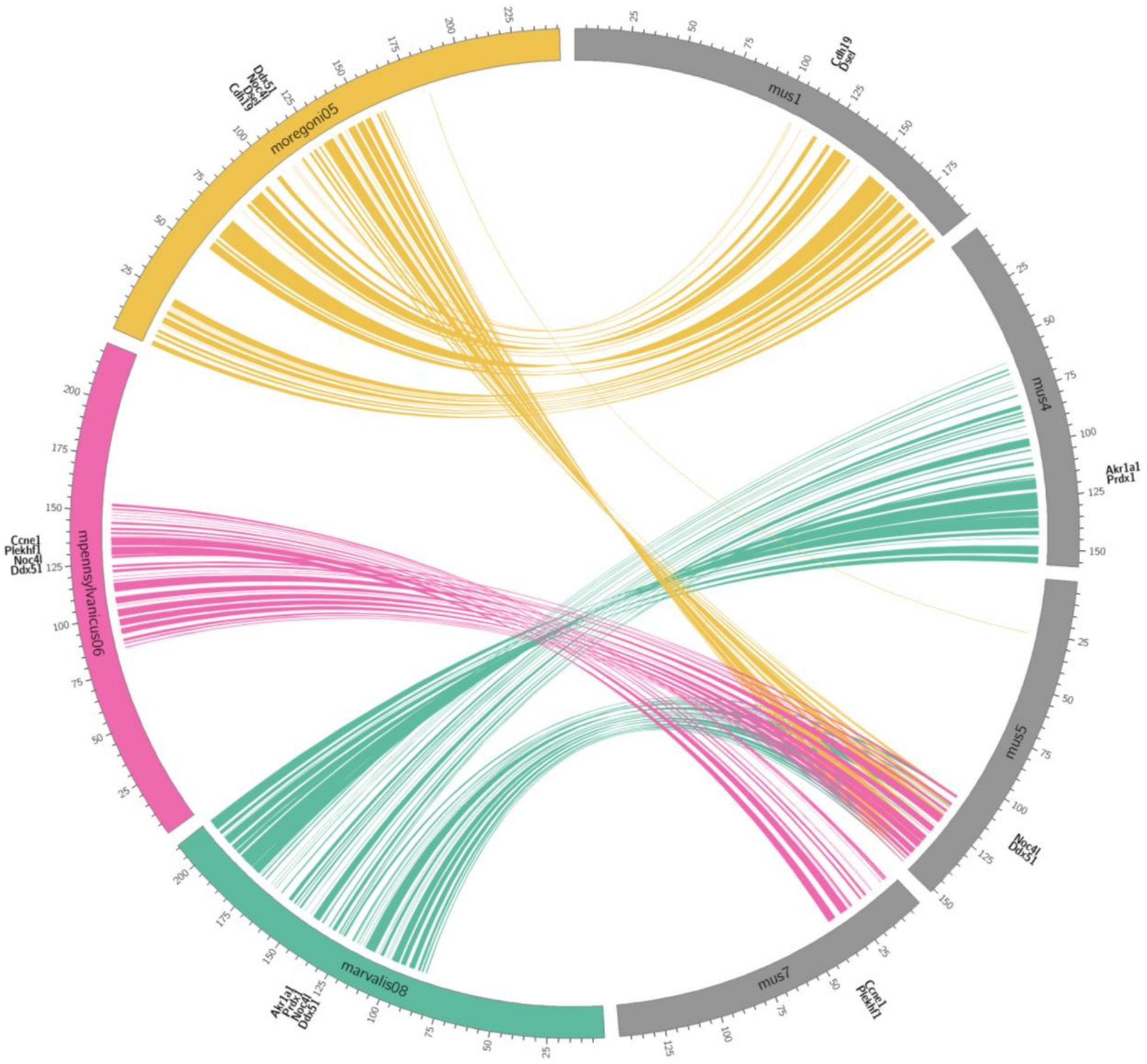
Circos plot highlighting conserved breakpoint on mouse chromosome 5 and its involvement in three independent fusions in *Microtus.* Ribbons show synteny between house mouse (*M. musculus*) chromosomes (grey) and three *Microtus* species: *M. arvalis* (teal), *M. pennsylvanicus* (pink), and *M. oregoni* (yellow). Numbers are chromosomes in *Mus* and the last two digits of scaffold IDs in *Microtus*. Scales are in Mb. Gene names around perimeter indicate genes that flank the three fusion points in *Microtus* and their syntenic positions in *M. musculus*.

To evaluate reuse of breakpoints in deeper evolutionary time, we used gene-based synteny to compare 2 Mb intervals spanning breakpoints in *Microtus* to annotated fragile sites in the human genome (Kumar et al. 2019). We found that 21/40 well-supported fusions overlap fragile sites on 10 human autosomes, with eight fusions overlapping fragile sites on two different chromosomes on each side of the inferred breakpoint (Supp. Tables 5 and 6). The proportions of each fusion type (i.e., Rb, telomeric, tandem) with fragile site overlap were similar to their frequency in the total dataset (Supp. Table 6), suggesting that the probability of breakpoint reuse is independent of fusion type. All independent fusions shared by three or more species overlapped fragile sites, including the two pairs of independent fusions syntenic to mouse chromosome 7 (see above; Supp. Fig. 8c), which collectively overlapped 2.2 Mb of a 7 Mb fragile site on human chromosome 11 (FRA11H) (Bester et al. 2013). These results provide long-read-based confirmation of patterns of chromosomal breakpoint reuse and associations between human fragile sites and breakpoints in other eutherian mammals identified in early comparative genomic studies (Pevzner and Tesler 2003; Murphy et al. 2005; Ruiz-Herrera et al. 2006).

### Impact of fusions on gene expression and retention

In the three-dimensional landscape of the nucleus, intrachromosomal chromatin interactions are structured into topologically associating domains (TADs). Chromosomal fusions and fissions can change TAD organization (Vara et al. 2021; Kuang, Yang, Wan, et al. 2026) and alter chromatin interactions across entire fused chromosomes (Yin et al. 2021) with potential effects on gene expression. For example, chromosomal breakpoints in the common shrew (*Sorex araneus*) are enriched for genes with seasonal expression differences in the brain (Thomas et al. 2026). However, whether proximity to a fusion alters local gene expression is currently unclear.

We used two approaches to test for effects of fusions on gene expression in the six focal *Microtus* species for which male multi-tissue transcriptome data were available (*M. californicus, M. ochrogaster, M. pennsylvanicus, M. montanus, M. oregoni, M. longicaudus*; see Methods). First, we tested for a difference between the mean expression of genes from 5 Mb intervals centered on fusion breakpoints and the mean expression of orthologs found within 2.5 Mb of a telomere on the syntenic chromosome ends of species that lacked a given fusion (see Methods). We also ran this comparison without regard to the genomic locations of the orthologs of fusion-adjacent genes in species without the focal fusion. We found that proximity to a fusion vs. an unfused chromosome end had no effect on the average expression of orthologous genes (Wilcoxon rank-sum, W = 1075120, Benjamini-Hochberg-corrected p = 0.75; Fig. 6a). However, the average expression of fusion-adjacent genes was significantly higher than that of orthologs in species without the fusion when the genomic location of these orthologs was unrestricted (Wilcoxon rank-sum, W = 7457142, Benjamini-Hochberg-corrected p = 0.031; Fig. 6b). These contrasting results may be explained in part by inversions arising from Robertsonian fusions that resulted in synteny between fusion-proximal genes and genes > 2.5 Mb from chromosome ends in species without the fusion.

**Figure 6.**
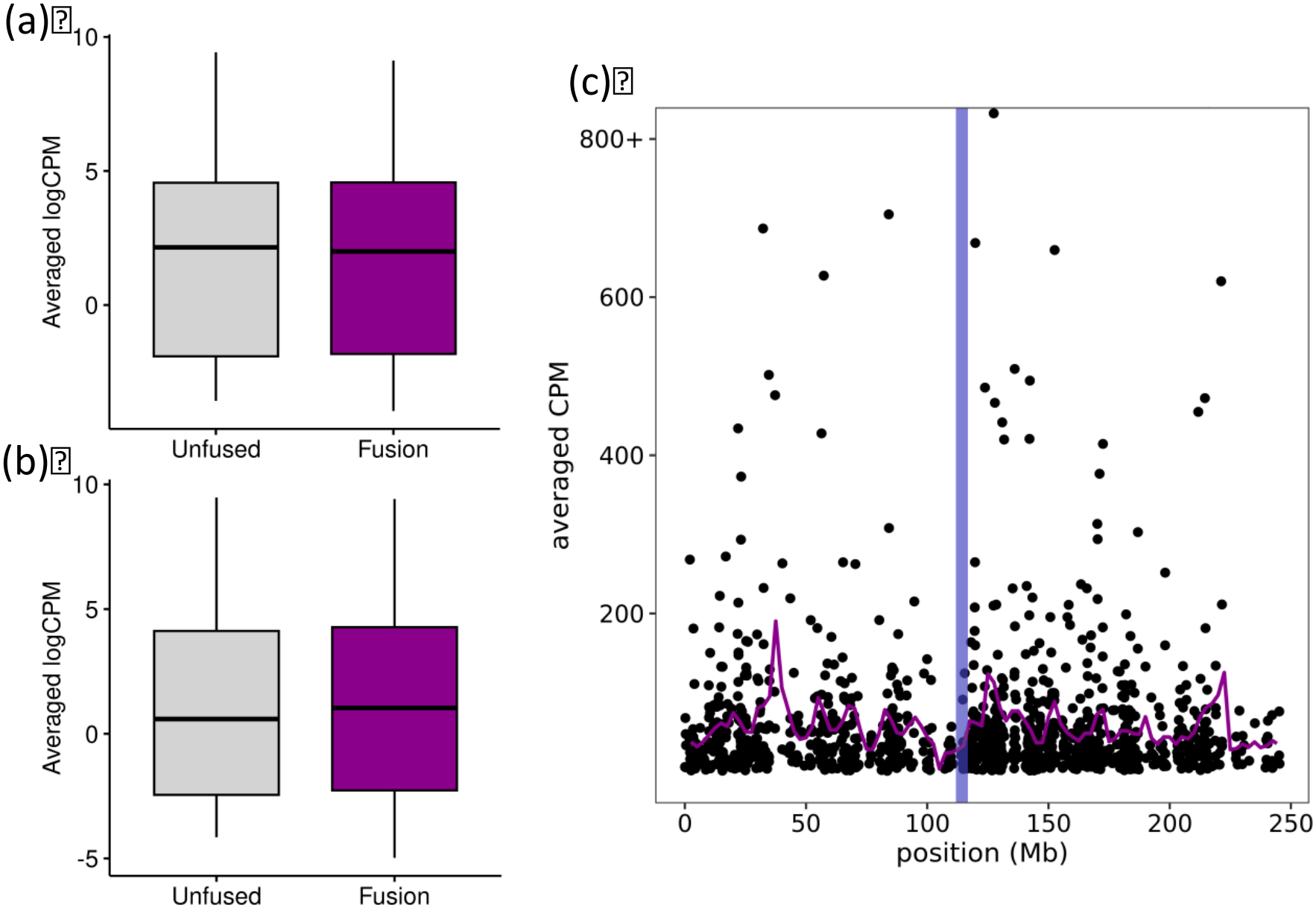
Effect of fusions on gene expression. a) Average normalized expression of genes ±2.5 Mb from fusion breakpoints compared to orthologs within 2.5 Mb of chromosome ends in species without the fusion (n = 793 unique genes). b) Average normalized expression of genes ±2.5 Mb from fusion breakpoints in at least one species with the fusion, compared to all orthologs in species without the fusion (n = 1094 unique genes). For both a) and b), logCPM values for each ortholog are averaged across tissues and males within species. c) Average normalized expression of genes on chromosome-level scaffold ptg000005l in *M. oregoni*. Plum line indicates average expression of all genes in 5 Mb sliding windows with a step size of 2.5 Mb; Purple bar indicates 5 Mb window around fusion. Each point represents a gene; logCPM values for each gene are averaged across tissues and males.

Second, to determine whether proximity to a breakpoint affects gene expression within species, we calculated average gene expression in 5 Mb sliding windows (step size 2.5 Mb) along chromosomes (telomeres at both ends)/scaffolds (missing one or both telomeres) that contained one or more fusions and looked for an effect of breakpoint proximity (±2.5 Mb) on average expression levels. There was no evidence for an effect of fusion proximity on expression level (Fig. 6c). We also found no evidence of gene loss in any fusion, suggesting that DNA lost in the process of chromosomal fusion is restricted to the telomeres and other repetitive content at the very ends of chromosomes. Taken together, these results suggest that fusions in *Microtus* did not catalyse major changes in local gene content or expression. However, higher average expression of orthologs near fusion breakpoints is intriguing and motivates finer grained analysis of the effect of fusions on chromatin interactions and gene regulation in these species.

## CONCLUSIONS

Large-scale structural mutations such as chromosome fusions and fissions can contribute to speciation (de Vos et al. 2020; Kuang, Yang, Gompert, et al. 2026) and adaptation (Guerrero and Kirkpatrick 2014; Liu et al. 2022; Du et al. 2025) but are poorly characterized in most species. As a chromosomally diverse, speciose lineage, *Microtus* voles are an ideal system in which to explore the causes and consequences of chromosome-level mutations. Using highly contiguous, long-read assemblies for seven closely related species, we show that fusions are substantially more common than fissions and are highly concentrated in *M. oregoni* and *M. montanus* relative to the other five species. Of 40 well-supported fusions, approximately one third feature independent re-use of the same breakpoints and approximately half exhibit gene-based synteny to known fragile sites in the human genome. This pattern of breakpoint re-use is in line with long-standing evidence that sites prone to double-strand breaks are conserved across eutherian mammals (Pevzner and Tesler 2003; Murphy et al. 2005; Ruiz-Herrera et al. 2006; Farré et al. 2019; Liu and Zhou 2025)

We find that genomic proportions of LTR retrotransposons are generally elevated in *Microtus* as compared to other mammals and that fusion breakpoints are enriched for LTRs relative to this high genomic background. Fusion breakpoints in other mammals, (e.g., primates (Hughes and Coffin 2001; Carbone et al. 2009; Carbone et al. 2014), bats (Lan et al. 2026), macropodid marsupials (Bulazel et al. 2007)) exhibit similar enrichment for transposable elements and other repetitive sequences. Determining whether these repetitive sequences are a primary cause or secondary consequence of fusion formation is an outstanding challenge (but see (Yin et al. 2021)). Using relative divergence of LTR pairs we find no evidence that LTR insertions cause breakpoints that resolve as fusions in *Microtus*. However, we cannot rule out an LTR-associated mechanism as gene conversion across LTRs can erase informative patterns of divergence (Trombetta et al. 2016). Karyotype polymorphisms are common in *Microtus*, including species studied here (Gill 1982; Frey et al. 2009); evaluation of these more recent fusions/fissions may provide insight into whether LTR insertions contribute to chromosomal breakage. It is also worth considering why transposable elements accumulate near existing fusion breakpoints. Recombination rate is reduced in intervals that are close to centromeres (Beadle 1932; Pazhayam et al. 2021) and/or far from chromosome ends (Haenel et al. 2018); both features are associated with reduced recombination near fusion breakpoints in wild house mice with Rb fusions (Marín-García et al. 2024). Thus, proximity to fusions may increase survival probabilities of TEs that would otherwise be removed by recombination.

Fusions can transform three-dimensional chromatin interactions (Vara et al. 2021; Yin et al. 2021; Kuang, Yang, Wan, et al. 2026) with the potential to affect gene regulation. Coarse-grained analysis of multi-tissue transcriptomes in six *Microtus* species did not reveal consistent effects of fusion proximity on gene expression levels, either between species with and without a given fusion, or within species on fused chromosomes. However, the average expression of genes within 2.5 Mb of a fusion breakpoint was higher than that of orthologs in species without the fusion. A better understanding of the relationship between fusions, chromatin organization, and gene regulation in *Microtus* awaits combined analysis of Hi-C contact maps, regulatory sequences, and expression at multiple spatial scales.

Beyond the mutational mechanisms and downstream consequences of fusions, why lineages such as *Microtus* fix fusions (or fissions) at high rates is a major open question (Martinez et al. 2017; Boman et al. 2024). Fusions and fissions are expected to be mildly deleterious when polymorphic due to an increased probability of aneuploid gametes in heterozygotes (White 1973) but can be fixed by genetic drift in small, isolated populations (Bush et al. 1977; Lande 1979; Walsh 1982). Given that *Microtus* voles are short distance dispersers (Sandell et al. 1991; Ostfeld and Manson 1996) and that many lineages underwent periods of population isolation during Pleistocene glacial cycles (Conroy and Cook 1999; Galbreath and Cook 2004), drift may have contributed to the persistence and ultimate fixation of large-scale chromosomal rearrangements. However, the same ecological and demographic arguments do not apply across all lineages with high rates of karyotype evolution, (e.g. canids (Nash et al. 2002), muntjacs (Yin et al. 2021), equids (Huang et al. 2014), *Nothobranchius* killifish (Krysanov and Demidova 2018), and Diptera (Blackmon et al. 2017)). A compelling alternative is that centromere drive (Henikoff et al. 2001) in female meiosis can favour transmission of either acrocentric or metacentric chromosomes, and thus promote fixation of fissions or fusions, respectively (Pardo-Manuel de Villena and Sapienza 2001; Yoshida and Kitano 2012; Blackmon et al. 2019). Dissecting the relative contributions of stochastic and deterministic processes to the fixation of large-scale chromosomal rearrangements is a future challenge for the field of structural evolution.

## METHODS

### Sampling

Animals used in this study for PacBio and Oxford Nanopore sequencing were as follows: a wild caught female *Microtus oregoni* from Cascade Head, OR and a wild caught male *M. montanus* from Sage Hen Creek Field Station (SHCFS), CA (University of California Riverside IACUC Protocols 20220009 and 82, OR Scientific Taking Permit 034-23, CA Scientific Collecting Permit S-220950005-22245-001), a wild caught male *M. longicaudus* from Starkey Experimental Forest, OR (U.S. Forest Service Starkey IACUC protocol 92-F-0004, OR Scientific Taking Permit 058-16, provided by T. Wilson), lab-bred male *M. ochrogaster* and *M. pennsylvanicus* (Cornell University, provided by A. G. Ophir), and a lab-bred male *M. arvalis* from a colony founded with animals from České Budějovice, Czechia (University of South Bohemia, provided by F. Sedláček). An additional male *M. longicaudus* from SHCFS and a male *M. californicus* from Kern River Valley, CA (MVZ:Mamm:240106, tissue loan from Museum of Vertebrate Zoology, Berkeley, CA, same site and capture date as the male used by Kozak et al. 2025 for primary genome assembly) were used for Oxford Nanopore sequencing only.

### Nucleotide extraction

High molecular weight (HMW) DNA for PacBio sequencing was extracted using the Nanobind Tissue Big DNA Kit (PacBio). HMW DNA for ultra-long Nanopore sequencing was extracted at the University of Wisconsin Biotechnology Center (Madison, WI). All HMW DNA extractions were from either spleen or kidney. RNA for transcriptome sequencing was extracted with the RNeasy Plus Mini Kit (Qiagen).

### Genome Sequencing

For *M. arvalis, M. ochrogaster, M. pennsylvanicus, M. montanus, M. oregoni* and *M. longicaudus*, we generated two complementary long-read datasets: PacBio HiFi reads and Oxford Nanopore ultra-long reads. PacBio HiFi libraries were prepared from sheared, size-selected genomic DNA and sequenced by circular consensus sequencing (CCS) on the PacBio Sequel II (*M. ochrogaster*) or Revio (all other species) platforms with 4 SMRT cells per genome at the University of Maryland Institute for Genome Sciences (Baltimore, MD). HiFi consensus reads were generated with SMRT Link under default parameters. Nanopore libraries were prepared with ultra-long read selection and sequenced at the University of Wisconsin Biotechnology Center on an Oxford Nanopore PromethION instrument using R10.4.1 flow cells. Bases were called with Dorado mode, and reads ≥ 50 kb were retained for assembly. For *M. californicus*, we generated new ultra-long Nanopore reads and combined them with the previously published HiFi data for this species (GCA_028537955.1 (Kozak et al. 2025)) prior to reassembly (below). All genome assemblies reported here were generated from PacBio HiFi and Oxford Nanopore ultra-long reads alone; no short-read, linked-read, optical-mapping, Hi-C or transcriptome data were used for assembly or scaffolding.

### Genome Assembly

Two independent, complementary whole-genome assemblies were produced for each species from the same HiFi and ultra-long Nanopore reads. Unless stated otherwise, all tools were run with default “standard” parameters.

### De novo assembly

First, HiFi reads were assembled with hifiasm (v0.20.0) (Cheng et al. 2021) using default settings, with the ultra-long Nanopore reads supplied through the --ul option to resolve repetitive regions and increase contiguity; the primary assembly was carried forward. Second, the same HiFi and ultra-long reads were assembled together with verkko (Rautiainen et al. 2023), which jointly integrates both read types within a single assembly graph to recover near telomere-to-telomere (T2T) sequence. Both assemblers were run with default parameters, producing two independent assemblies per genome that were compared and reconciled as described below.

### Telomere identification and assembly selection

Telomeric repeat arrays were annotated in both assemblies with tidk (Brown et al. 2025) by searching for the canonical vertebrate telomere motif (TTAGGG)n using a 10 kb window; a window was scored as telomeric when it contained ≥ 50 copies of the motif or its reverse complement. A scaffold was classified as telomere-to-telomere (T2T) when telomeric arrays were present at both ends, and as single-telomere (1T) when present at one end only. For each chromosome we compared the hifiasm and verkko assemblies and carried forward the more complete representation, preferring scaffolds that were T2T in one or both assemblies.

### Manual gap closing

To close a subset of the remaining within-chromosome gaps, ultra-long Nanopore reads were aligned back to the assembly with Winnowmap2 (Jain et al. 2022), which is optimized for accurate mapping within long, repetitive sequence, and the alignments were processed with SAMtools (Danecek et al. 2021). We manually inspected the reads crossing each gap and, where one or more ultra-long reads unambiguously spanned the flanking contigs, used the spanning read(s) to order, orient and join the contigs and to fill the intervening sequence. Closed regions were re-polished against the supporting reads and merged back into the assembly.

### Assembly evaluation

Coverage, contiguity and completeness of the final, curated assemblies were assessed using BUSCO (v.6.0.0) (Tegenfeldt et al. 2025) in *genome* mode with the *rodentia_odb12* dataset and default parameters. Visualisation was performed with BlobTools2 (v4.5.0) (Challis et al. 2020).

### Genome Annotation

Structural and functional genome annotations were generated using Liftoff (v1.6.3) (Shumate and Salzberg 2021). Briefly, Liftoff maps good-quality annotated gene sequences from a reference genome to a target genome using minimap2. This generates a GFF file for the target genome. We used a male *M. oregoni* genome and genome annotation (Mior12, Genbank genome accession number: GCA_018167655.1; RefSeq annotation accession number: GCF_018167655.1) as a reference for the seven *Microtus* genomes used in this study. We compared this approach with the Braker (v3.0) (Gabriel et al. 2024) annotation pipeline using *M. pennsylvanicus*. Results were overall similar but, given that the computational time for Liftoff was considerably lower and that Liftoff performed better at retrieving ancestral sex-linked genes, we favoured the Liftoff approach. Liftoff identified 27,709 genes in *M. californicus*, 28,323 genes in *M. longicaudus*, 27,525 in *M. montanus*, 28,473 in *M. ochrogaster*, 27,653 in *M. oregoni*, and 27,181 in *M. pennsylvanicus* (vs. 27,839 using Braker).

### Annotation of Repetitive Sequences

Telomeres were identified as described above, with 10 kb windows on a scaffold and defined as telomeres if they contained at least 50 instances of the input string, “TTAGGG”, or its reverse complement. To annotate and mask our genomes for repetitive sequences we used the Earl Grey (v7.0.1) (Baril et al. 2024) TE Annotation pipeline, including TE library clustering (-c) and Helitron detection (-e), with the Mammalia library from Dfam release 3.9 (Hubley et al. 2016; Storer et al. 2021). We identified segmental duplications (SDs) using BISER (v1.4) (Išerić et al. 2022) with the autosomal scaffolds from masked genomes, and retained SDs longer than 1kb with >=90% shared sequence identity.

### Whole-Genome Alignment

We used minimap2 (Li 2018; Li 2021) to pairwise align each of our seven genomes to one another, with parameters -cx asm5. Alignments shorter than 20kbp were removed using the MCScanX2Link.pl script from NGenomeSyn (He et al. 2023). Genome synteny plots were also generated with NGenomeSyn (He et al. 2023). When plotting Figure 1b, the minimum alignment length between *M. arvalis* and *M. californicus* was lowered to 10kbp to limit breaks in contiguity.

### Phylogenomic Inference

We combined our six newly sequenced *Microtus* genomes with nine publicly available genomes (Table 2) for other species of *Microtus* and their close relatives, including representatives from *Alexandromys*, *Arvicola, Chionomys,* and *Neodon*. Using phyluce v1.7.3 (Faircloth et al. 2012; Faircloth 2016) and its associated 5k UCE probe set, we extracted UCEs from each species plus 1000bp of flanking region. This yielded 2,863 unique UCE loci, which we reduced to the 2,717 loci that were found in four or more species. We aligned each UCE locus with MAFFT (v7.505) (Katoh and Standley 2013) using --adjustdirectionaccurately and otherwise default parameters, then trimmed the alignments with TrimAl (v1.4.1) (Capella-Gutiérrez et al. 2009) using a gap threshold of 0.5. We then used IQ-TREE2 (v2.2.2.6) (Minh et al. 2020) to infer a maximum likelihood species tree with each UCE locus concatenated and partitioned (Chernomor et al. 2016), as well as individual gene trees. Best-fit substitution models were chosen with ModelFinder (Kalyaanamoorthy et al. 2017). In all cases, we assessed branch support using ultrafast bootstrap approximation (UFBoot) (Hoang et al. 2018) and corrected approximate likelihood ratio test (SH-aLRT) (Guindon et al. 2010), both with 1000 replicates. We also used IQ-TREE2 to calculate gene and site concordance factors (Minh et al. 2020). We visualised our phylogeny with the R (v4.1.4) (R Core Team 2024) packages ggtree (v3.12.0) (Yu 2020), ape (v5.8) (Paradis and Schliep 2019), and treeio (v1.28.0) (Wang et al. 2020).

### Parsimony reconstruction of fusions and fissions

To map chromosomal rearrangements onto our phylogeny, we created a character matrix of fusions and fissions between and within syntenic regions (Supp. Table 4). Syntenic regions were assigned based on the autosomes of the *M. arvalis* genome, five of which are large metacentrics and seventeen of which are acrocentric (Lemskaya et al. 2010). Counting each arm of the five metacentrics as one syntenic “block” (for a total of 10), we therefore had 27 syntenic regions in total. We infer these five metacentrics to be the result of chromosome fusions on the basis of cross-species chromosome painting (Lemskaya et al. 2010). By tracking the rearrangements of each of these syntenic regions across whole-genome alignments, we created an initial character matrix of 34 fusions and 6 fissions among syntenic regions. We imported this matrix and a cladogram for the seven species into Mesquite (v4.01) (Maddison and Maddison 2025) and used the “Trace All Characters” function to infer the most parsimonious placement of character state transitions (Fig. 1a). Where possible, characters with equally parsimonious placements were resolved on the basis of 2n for each species. As the *M. montanus* karyotype contains several large metacentrics that we were unable to fully assemble, we inferred an additional 9-10 fusions that would be necessary to achieve the correct number of chromosomes (purple bars in Fig. 1a) but that we could not localize with confidence.

### Identification and analysis of breakpoints involved in chromosome fusions

To identify and characterize breakpoints where two chromosomes had fused, we examined scaffolds in our focal genomes that contained at least two syntenic regions, defined by their homology to *M. arvalis* chromosomes (Fig. 1b, Supp. Table 3). To constrain our analyses to the fusion breakpoints that could be confidently identified, we only considered the space between two syntenic regions as a true fusion breakpoint if the homologous, unfused scaffolds in other genomes had telomeres at the adjoining ends. Using this framework, we extracted a total of 40 fusion breakpoints, ranging from one in *M. californicus* to fifteen in *M. oregoni*. 14 contained interstitial telomeres. This set of well-supported fusion breakpoints represents 27 of the 34 fusions inferred from whole-genome alignment in our character matrix.

For each of the 40 well-supported fusion breakpoints, we used *Microtus* whole genome alignments to obtain the coordinates of the narrowest possible gap between the neighbouring syntenic regions. To test if fusions contained characteristic features, we extracted 2 Mb of sequence – 1 Mb from either side of the centre of the smallest gap - using SeqKit (v2.4.0) (Shen et al. 2024). We compared the distribution of interspersed repeats between fusion points, random 2 Mb windows, and the genome average. We calculated the percentage of each window occupied by interspersed repeats or SDs using the output bed files from Earl Grey (Baril et al. 2024) and BISER (Išerić et al. 2022). Differences between regions – fusions, random windows, and whole-genome – were tested with ANOVA followed by Tukey’s HSD Test in R. For visualization of repeat structure and sequence homology between fusion points and unfused ends in StainedGlass (Vollger et al. 2022), we extracted 5 Mb of sequence (2.5 Mb on either side of putative breakpoints) to capture centromeres and other large, higher-order repeat structures.

To identify possible “ghosts” of decayed centromeres, we used ModDotPlot (Sweeten et al. 2024) to compare the similarity of fusions and unfused ends, both with and without candidate centromeres and repeat structures, from within the same species. We used the same 5 Mb regions as before and fixed the window size of each pairwise comparison at 5000 bp. We then produced dot plots of each fusion against itself, and against every extracted 5 Mb region from the same species. If there was a clear repeat structure that could be identified on other scaffolds, we regarded that as evidence for the presence of a candidate centromere. If there was no repetitive structure, and no similarity to such repeats on other scaffolds, we classed the putative centromere as absent. For evidence of a centromere “ghost”, we required that the repetitive sequence had decayed such that there was no longer any clear structure to the repeat, but still high similarity to other putative centromeric sequences across multiple contiguous windows. Examples of regions with centromere ghosts can be seen in Supp. Fig 9.

To calculate the genetic distance between pairs of LTRs, we used the output of LTR_FINDER (Xu and Wang 2007) generated in the Earl Grey (Baril et al. 2024) pipeline to get coordinates of each pair. While the final TE annotations from Earl Grey include LTRs, they do not include the coordinates of specific regions of each LTR, whereas LTR_FINDER identified fewer LTRs but includes more specific coordinates. Pairs of LTR coordinates were compiled into a bed file with custom R scripts. Each sequence pair was than extracted with seqtk (Li 2025), aligned in R using the AlignSeqs() function from DECIPHER (v3.8.1) (Wright 2024). The genetic distance (Kimura 1980) between each pair was calculated with ape (v5.8) (Paradis and Schliep 2019).

To evaluate the potential for fusion-associated gene loss, truncation, or fusion, we used a combination of blastn (Altschul et al. 1997) and our genome annotations to identify genes within the last 1 Mb of unfused ends and to check for corresponding intact orthologs across fusion breakpoints. We found no evidence of fusion-associated effects on ortholog presence or structure but noticed that fusions in different species sometimes shared the same genes. We therefore used gene synteny to classify each side of each fusion breakpoint according to its position in the house mouse reference genome assembly (GRCm39). Fusions that were syntenic to the same location in the mouse genome on one side of the breakpoint but to a different mouse chromosome on the other side were considered evolutionarily independent. To confirm classifications based on gene synteny, we aligned the mouse genome to our *Microtus* genomes with minimap2 (v2.24) (Li 2018; Li 2021) using parameters -cx asm20, and retained alignments of at least 2 Kb in length. Mouse-*Microtus* alignments at independent fusion breakpoints shared by three species were visualized in Circos (v0.69.9) (Fig. 6, Supp. Fig. 8) (Krzywinski et al. 2009). To evaluate overlap between fusion breakpoints and fragile sites in the human genome, we downloaded gene lists for all fragile sites in the HumCFS database (http://webs.iiitd.edu.in/raghava/humcfs/; (Kumar et al. 2019)) and searched for syntenic genes in the 2 Mb intervals centred on fusion breakpoints. Intervals with a minimum overlap of two neighbouring genes were considered syntenic.

### Transcriptome production, processing and mapping

Total RNA extractions from 10 tissues (liver, heart, spleen, kidney, lung, testis, seminal vesicle, hypothalamus, prefrontal cortex, olfactory bulb) for 6-10 adult males per species (*M. californicus, M. ochrogaster, M. pennsylvanicus, M. montanus, M. oregoni, M. longicaudus*) were sent to Novogene (Sacramento, CA, USA) for unstranded library prep and 150bp paired-end sequencing on the Novaseq platform. Samples were sent in four batches. We filtered out reads with a 3’ end minimal quality below 30 or a length below 75bp, trimmed 3’ adapters (-A/-a AGATCGGAAGAGC), N’s in flanking regions, and poly-A/T tails and poly-Gs. Trimming was done with cutadapt (v5.0) (Martin 2011). Trimmed reads for each species were mapped to that species’ genome using STAR (v2.7.11b) (Dobin et al. 2013), using the multi-sample 2-pass mode. We allowed for a maximum of 3 mismatches per 150 bp read (--outFilterMismatchNoverLmax 0.02) and allowed multimapping reads (--outFilterMultimapNmax 50 --winAnchorMultimapNmax 50) because *Microtus* genomes contain a lot of duplicated genes that we wanted to capture. Due to a problem at the sequencing facility that could not be resolved, there was a high level of mismatch between read pairs in one of the batches that resulted in low mapping rates using paired-end mode. To address this issue and maintain consistency across the dataset, we used single-end mapping (read 1) for all samples. We used the Count Corrector (CoCo) rescue pipeline (Deschamps-Francoeur et al. 2019) to retrieve multimapping reads. Coco distributes multimappers proportionally based on uniquely mapping reads. Therefore, total reads counts = sum(uniquely mapping reads + proportion of multimappers). We concatenated each sample file into a matrix of read counts that included all samples and species. The read count matrix was transformed into a DGEList object that included sample ID and gene annotations, using *edgeR* (Robinson et al. 2010) in R (v4.5.2) (R core team 2024). We used a minimum threshold of 10 read counts per sample in the tissue with the smallest number of biological replicates; minimally, 10 reads x 6 samples = 60 reads across the six biological replicates. Genes that fell below this threshold were filtered out. Library sizes were normalized across all samples (TMM normalization) and read counts were normalized to counts per million (CPM) using effective normalized library sizes and log2 transformation to reduce variance. This returns logCPMs that were corrected for batch effects using the removeBatchEffect() function from the *limma* package (Ritchie et al. 2015).

### Tests for effects of fusions on gene expression

To test for a general effect of fusions on gene expression we produced two datasets. In the first we retained only genes overlapping a 5 Mb interval centered on a fusion (‘fusion’) in at least one species that were orthologous to genes located within 2.5 Mb of unfused ends in other species (‘unfused’). The second dataset included the same fusion genes plus, for fusions with breakpoints shared between species, any additional orthologs that were within 2.5 Mb of the breakpoint in at least one species but >2.5 Mb from the breakpoint in one or more other species. We refer to this gene set as ‘fusion-associated’. Similarly, we expanded the unfused gene set to include those orthologs of fusion-associated genes that were >2.5 Mb from unfused ends in one or more species (‘unfused-associated’). Given that genome annotations for each species were produced based on a single reference, many orthologs between species had the same gene ID. Nonetheless, some one-to-one or one-to-many orthologs had different IDs. For these, gene IDs were corrected manually to match across species. Highly duplicated genes leading to many-to-many orthologs (e.g., ribosomal RNAs) were included but restricted to orthologs with the same ID prefix (e.g., “LOC12132288_”) for which at least one copy was in the fusion range in at least one species. LogCPMs for each gene were averaged across tissues, samples, and species within the two datasets defined above: all orthologs in fusion and unfused (n = 793 unique genes), and all orthologs in fusion-associated and unfused-associated (n = 1094 unique genes). Comparisons between these two pairs of groups were made with Wilcoxon rank-sum tests with Benjamini-Hochberg-corrected p-values.

To evaluate potential effects of fusions on gene expression within a single chromosome, we created species-specific DGElists based on the main DGElist generated above. We filtered out species-specific genes with low expression and re-normalized library sizes. Read counts were normalized to CPM and averaged across all individuals and tissues per gene ID. We then mapped the average CPM of each gene along fusion-containing scaffolds/chromosomes and calculated a moving average of CPM values over 5 Mb overlapping sliding windows with a 2.5 Mb step.

## DATA AVAILABILITY

The seven genome assemblies reported in this paper have been deposited on GenBank with the BioProject ID PRJNA1569054. Scripts and data used in analyses are archived on GitHub (<u>github.com/jjh359/vole-synteny-2026</u>) and on Dryad (DOI pending).

## ACKNOWLEDGEMENTS

We thank Ayala Berger, Chris Conroy, and František Sedláček for their help acquiring samples, and Bonginkosi Gumbi for help with RNA extraction. We are grateful to Alan Brelsford, Jessica Purcell, and Jeremy Searle for their advice and feedback on the analyses and manuscript. We also thank James Speers at University of Wisconsin Biotechnology Center and Luke Tallon and staff at University of Maryland Institute for Genome Sciences for working with us to obtain the best possible results for Oxford Nanopore and PacBio sequencing, respectively. Computations were performed using the computer clusters and data storage resources of the University of California Riverside High-Performance Computing Center, which were funded by grants from NSF (MRI-2215705, MRI-1429826) and NIH (1S10OD016290-01A1).

