## Supplementary material for "Comparative genomics of extreme chromosomal rearrangements in *Microtus* voles": Supp. Fig

**SUPPLEMENTARY INFORMATION**

**TABLES**

**Supplementary Table 1: Comparing genome assembly statistics for six new *Microtus* genomes with existing assemblies.**

Genome completeness was assessed with BUSCO (Tegenfeldt et al. 2025) using the *rodentia_odb12* dataset, which include 12,364 BUSCO groups. C = Completeness. S = Single-copy. D = Duplicated. F = Fragmented. M = Missing. BUSCO values of NA indicate the value was not provided in the original publication.

Included as a separate excel file.

**Supplementary Table 2: Species used in phylogenomic analyses**

Species in bold font represent our six new genomes; species in italics were used in analyses of chromosomal rearrangements.

| Species | GenBank Accession | Citation | Number of UCEs |
| --- | --- | --- | --- |
| Microtus agrestis | GCA_902806755.1 | Unpublished | 2539 |
| ***Microtus arvalis*** | NA | This paper | 2609 |
| *Microtus californicus* | GCA_028537955.1 | (Kozak et al. 2025) | 2521 |
| ***Microtus longicaudus*** | NA | This paper | 2577 |
| ***Microtus montanus*** | NA | This paper | 2645 |
| Microtus obscurus | GCA_963919715.1 | Unpublished | 2593 |
| ***Microtus ochrogaster*** | NA | This paper | 2141 |
| ***Microtus oregoni*** | NA | This paper | 2632 |
| ***Microtus pennsylvanicus*** | NA | This paper | 2645 |
| Microtus richardsoni | GCA_019206885.2 | (Duckett et al. 2021) | 2280 |
| Alexandromys fortis | GCA_014885135.2 | Unpublished | 2568 |
| Alexandromys oeconomus | GCA_963919705.1 | Unpublished | 2599 |
| Neodon fuscus | GCA_047571435.1 | (Yang et al. 2025) | 2572 |
| Chionomys nivalis | GCA_950005125.1 | (Janžekovič and Kryštufek 2025) | 2614 |
| Arvicola amphibius | GCA_903992535.2 | (Carpenter et al. 2021) | 2582 |

**Supplementary Table 3: Summary of fusion breakpoints**

For confidently identified fusions in our set of genomes, we list the species with the fusion; the closest relative to that species without the fusion; the scaffold with the fusion; coordinates for the 2mb window used in analyses of fusions; the inferred type of fusion; the number of bases from the ends of the two unfused chromosomes that do not align to the fusion (Lost bases); and number of missing telomeric monomers (n(TTAGGG), defined as the total number of TTAGGG copies in the last 1mb of the two unfused chromosomes, minus the number of TTAGGG copies in the 2mb fusion window). Negative numbers therefore mean an increase in the number of bases/monomers. A “−” indicates that the number of lost bases could not be measured. Superscript numbers identify the six unclassified fusions in *M. oregoni* and the reasons for their failed classification. 1: Inversion relative to MiloNHptg00000006l. 2: Inversion relative to *M. longicaudus* MiloNHptg00000049l. 3: ~10 Mb of additional sequence on *M. longicaudus* MiloNHptg00000042l*.* 4: Inversion relative to *M. longicaudus* MiloNHptg00000023l. 5: Inversion relative to *M. longicaudus* MiloNHptg00000016l. 6: Inversions relative to *M. longicaudus* MiloNHptg00000017l and MiloNHptg00000052l.

| Fusion ID | Species with: | | Fusion Scaffold | Fusion Coordinates (bp) | Type of Fusion | Lost | |
| --- | --- | --- | --- | --- | --- | --- | --- |
|  | Fusion | Unfused |  |  |  | Bases (bp) | n(TTAGGG) |
| 1 | *M. arvalis* | *M. californicus* | ARVNHptg000006l | 102357954-104357954 | Robertsonian | 438822 | 61773 |
| 2 | *M. arvalis* | *M. californicus* | ARVNHptg000013l | 95956947-97956947 | Unclassified | 238481 | -2270 |
| 3 | *M. arvalis* | *M. ochrogaster* | ARVNHptg000008l | 126911719-128911719 | Tandem | 3531746 | 1262 |
| 4 | *M. arvalis* | *M. californicus* | ARVNHptg000018l | 96634402-98634402 | Unclassified | − | − |
| 5 | *M. arvalis* | *M. pennsylvanicus* | ARVNHptg000001l | 43149146-45149146 | Robertsonian | 834946 | 5661 |
| 6 | *M. californicus* | *M. pennsylvanicus* | CalNHptg000013l | 42628306-44628306 | Robertsonian | 829854 | -45201 |
| 7 | *M. ochrogaster* | *M. californicus* | ptg000057l | 82960867-84960867 | Tandem | 3331883 | 73104 |
| 8 | *M. ochrogaster* | *M. californicus* | ptg000012l | 54769032-56769032 | Tandem | 2120900 | 52375 |
| 9 | *M. pennsylvanicus* | *M. montanus* | PennNHptg000002l | 39958510-41958510 | Robertsonian | 1359176 | -146 |
| 10 | *M. pennsylvanicus* | *M. montanus* | PennNHptg000006l | 127752391-129752391 | Robertsonian | 8505 | -520 |
| 11 | *M. pennsylvanicus* | *M. longicaudus* | PennNHptg000021l | 113164964-115164964 | Telomeric | 159225 | 3937 |
| 12 | *M. pennsylvanicus* | *M. ochrogaster* | PennNHptg000015l | 70176602-72176602 | Robertsonian | 2653273 | 11419 |
| 13 | *M. pennsylvanicus* | *M. californicus* | PennNHptg000017l | 54224152-56224152 | Robertsonian | 1787792 | 17578 |
| 14 | *M. pennsylvanicus* | *M. californicus* | PennNHptg000009l | 52529105-54529105 | Robertsonian | 2385674 | 53446 |
| 15 | *M. pennsylvanicus* | *M. californicus* | PennNHptg000013l | 62562834-64562834 | Tandem | 1809460 | 71612 |
| 16 | *M. montanus* | *M. pennsylvanicus* | MntNHptg000024l | 46638978-48638978 | Robertsonian | 973263 | 2817 |
| 17 | *M. montanus* | *M. pennsylvanicus* | MntNHptg000024l | 85415890-87415890 | Robertsonian | 835484 | 4591 |
| 18 | *M. montanus* | *M. longicaudus* | MntNHptg000026l | 69565417-71565417 | Telomeric | 148933 | 3884 |
| 19 | *M. montanus* | *M. ochrogaster* | MntNHptg000027l | 70978679-72978679 | Telomeric | 2479496 | 11389 |
| 20 | *M. montanus* | *M. pennsylvanicus* | MntNHptg000002l | 79297404-81297404 | Telomeric | 221901 | 4810 |
| 21 | *M. montanus* | *M. californicus* | MntNHptg000003l | 73297590-75297590 | Robertsonian | 3210890 | 17538 |
| 22 | *M. montanus* | *M. californicus* | MntNHptg000033l | 66525084-68525084 | Tandem | 1569873 | 71505 |
| 23 | *M. montanus* | *M. californicus* | MntNHptg000001l | 48842184-50842184 | Robertsonian | 2369643 | 53444 |
| 24 | *M. longicaudus* | *M. pennsylvanicus* | MiloNHptg000006l | 38642754-40642754 | Telomeric | 156082 | 3523 |
| 25 | *M. longicaudus* | *M. ochrogaster* | MiloNHptg000008l | 18993816-20993816 | Tandem | 2479512 | 11396 |
| 26 | *M. oregoni* | *M. longicaudus* | CVNoHapsptg000006l | 51534807-53534807 | Telomeric | 132079 | 3350 |
| 27 | *M. oregoni* | Undefined | CVNoHapsptg000006l | 98420220-100420220 | Unclassified^1^ | − | − |
| 28 | *M. oregoni* | *M. longicaudus* | CVNoHapsptg000006l | 263278588-265278588 | Unclassified^2^ | − | − |
| 29 | *M. oregoni* | *M. longicaudus* | CVNoHapsptg000006l | 366307741-368307741 | Telomeric | 346563 | 5180 |
| 30 | *M. oregoni* | *M. longicaudus* | CVNoHapsptg000001l | 114119886-116119886 | Telomeric | 246117 | 2133 |
| 31 | *M. oregoni* | *M. longicaudus* | CVNoHapsptg000001l | 182872626-184872626 | Telomeric | 208726 | 5095 |
| 32 | *M. oregoni* | *M. longicaudus* | CVNoHapsptg000002l | 98931320-100931320 | Tandem | 44627 | 3818 |
| 33 | *M. oregoni* | *M. longicaudus* | CVNoHapsptg000005l | 113337795-115337795 | Telomeric | 33751 | 3070 |
| 34 | *M. oregoni* | *M. longicaudus* | CVNoHapsptg000003l | 41303849-43303849 | Unclassified^3^ | 363437 | 6193 |
| 35 | *M. oregoni* | *M. longicaudus* | CVNoHapsptg000003l | 103764433-105764433 | Robertsonian | 3017170 | 5966 |
| 36 | *M. oregoni* | *M. longicaudus* | CVNoHapsptg000003l | 168644061-170644061 | Unclassified^4^ | − | − |
| 37 | *M. oregoni* | *M. longicaudus* | CVNoHapsptg000003l | 218474613-220474613 | Telomeric | 39824 | 867 |
| 38 | *M. oregoni* | *M. longicaudus* | CVNoHapsptg000008l | 117129162-119129162 | Robertsonian | 5096332 | 35924 |
| 39 | *M. oregoni* | *M. longicaudus* | CVNoHapsptg000008l | 39692049-41692049 | Unclassified^5^ | 96269 | 3946 |
| 40 | *M. oregoni* | *M. longicaudus* | CVNoHapsptg000007l | 83230383-85230383 | Unclassified^6^ | − | 71814 |

**Supplementary Table 4: Character matrix representing fusion (.) and fission (*) of syntenic regions in *Microtus* species.**

| ID^1^ | Character^2^ | *M. pennsylvanicus* | *M. montanus* | *M. oregoni* | *M. longicaudus* | *M. ochrogaster* | *M. californicus* | *M. arvalis* |
| --- | --- | --- | --- | --- | --- | --- | --- | --- |
| 1 | 1.2 | 0 | 0 | 0 | 0 | 0 | 0 | 1 |
| 2 | 1.7 | 0 | ? | 1 | 0 | 0 | 0 | 0 |
| 3 | 2* | 1 | 1 | 1 | 1 | 0 | 0 | 0 |
| 4 | 2a.5 | 1 | ? | 0 | 0 | 0 | 0 | 0 |
| 5 | 2a.15 | 0 | 0 | 1 | 0 | 0 | 0 | 0 |
| 6 | 2b.10b | 0 | 1 | 0 | 0 | 0 | 0 | 0 |
| 7 | 2b.20 | 0 | 0 | 1 | 0 | 0 | 0 | 0 |
| 8 | 2b.23 | 0 | 0 | 1 | 0 | 0 | 0 | 0 |
| 9 | 3.4 | 0 | 0 | 0 | 0 | 0 | 0 | 1 |
| 10 | 3.16 | 0 | ? | 1 | 0 | 0 | 0 | 0 |
| 11 | 3.18 | 0 | ? | 1 | 0 | 0 | 0 | 0 |
| 12 | 4.19 | 1 | 1 | 1 | 0 | 0 | 0 | 0 |
| 13 | 5.6 | 0 | 0 | 0 | 0 | 0 | 0 | 1 |
| 14 | 5.8 | 0 | ? | 1 | 0 | 0 | 0 | 0 |
| 15 | 6.26 | 0 | 0 | 1 | 0 | 0 | 0 | 0 |
| 16 | 7.8 | 0 | 0 | 0 | 0 | 0 | 0 | 1 |
| 17 | 7.19a | 1 | 0 | 0 | 0 | 0 | 0 | 0 |
| 18 | 9.10 | 0 | 0 | 0 | 0 | 0 | 1 | 1 |
| 19 | 9.22 | 0 | 0 | 1 | 0 | 0 | 0 | 0 |
| 20 | 10* (Type 1) | 0 | 0 | 0 | 0 | 1 | 0 | 0 |
| 21 | 10* (Type 2) | 1 | 1 | 1 | 1 | 0 | 0 | 0 |
| 22 | 10a.19 | 0 | 0 | 1 | 0 | 0 | 0 | 0 |
| 23 | 10b.16 (+ Inversion) | 0 | 0 | 1 | 0 | 0 | 0 | 0 |
| 24 | 10b.20 | 0 | 0 | 0 | 1 | 0 | 0 | 0 |
| 25 | 10b.24 | 0 | 1 | 0 | 0 | 0 | 0 | 0 |
| 26 | 11.18 | 1 | 1 | 1 | 1 | 0 | 0 | 0 |
| 27 | 12.15 | 1 | 1 | 1 | 1 | 0 | 0 | 0 |
| 28 | 13.14 | 0 | 1 | 1 | 0 | 0 | 0 | 0 |
| 29 | 13.23 | 0 | 0 | 0 | 0 | 1 | 0 | 0 |
| 30 | 14.27 | 0 | 0 | 1 | 0 | 0 | 0 | 0 |
| 31 | 15* | 0 | 0 | 0 | 1 | 0 | 0 | 0 |
| 32 | 16.2 | 1 | 1 | 1 | 0 | 0 | 0 | 0 |
| 33 | 17.22 | 1 | 1 | 1 | 0 | 0 | 0 | 0 |
| 34 | 17.24 | 0 | 0 | 1 | 0 | 0 | 0 | 0 |
| 35 | 19* | 1 | 0 | 0 | 0 | 0 | 0 | 0 |
| 36 | 20.21 | 0 | 0 | 0 | 0 | 1 | 0 | 0 |
| 37 | 21.26 | 1 | 1 | 1 | 0 | 0 | 0 | 0 |
| 38 | 23.27 | 0 | 1 | 0 | 0 | 0 | 0 | 0 |
| 39 | 24.25 | 0 | 0 | 1 | 0 | 0 | 0 | 0 |
| 40 | 20* | 0 | 0 | 0 | 1 | 0 | 0 | 0 |
| NA | X.Y | 0 | 0 | 1 | 0 | 0 | 0 | 0 |

^1^Corresponds to bars on Figure 1b.

^2^Characters were derived from a set of 27 autosomal syntenic blocks in *M. arvalis,* each of which represents a fusion or fission event. The numbers of each syntenic block can be recapitulated by counting across the *M. arvalis* assembly in Main Figure 1b, with each block being represented by a different colour, and with blocks 1-10 each representing an arm of the five *M. arvalis* metacentrics. Two numbers joined by a dot (e.g. 1.2) indicate a fusion between those two syntenic blocks. A single number with a star (e.g. 2*) indicates a fission in that block. Where two halves post-fission are involved in further rearrangements, the halves are appended with a or b (e.g. 2a and 2b), with a indicating the larger half. 10* appears twice, indicated by Type 1 and Type 2, as two distinct fission events occurred in block 10. For each character, absence or presence are indicated by 0 or 1, respectively. Several ambiguous characters are marked with a ? in *M. montanus*, as cytological data indicates that not all of the metacentric chromosomes have been fully assembled, with some scaffolds likely representing single arms. Ambiguous fusions in *M. montanus* are a) present in either *M. oregoni* or *M. pennsylvanicus* and b) involve a scaffold with one end putatively involved in the fusion and the opposite end capped with a telomere.

**Supplementary Table 5:** Gene synteny-based comparisons of fusions to human fragile site database.

Included as a separate excel file.

**Supplementary Table 6:** Fusions that overlap human fragile sites based on gene synteny.

| **Species** | **Fusion ID** | **Fusion type** | **Overlapping fragile site 1^a^** | **Overlapping fragile site 2^b^** |
| --- | --- | --- | --- | --- |
| *M. arvalis* | 1 | Robertsonian | FRA16A |  |
| *M. arvalis* | 2 | Unclassified | FRA6D |  |
| *M. arvalis* | 3 | Tandem | FRA12E |  |
| *M. arvalis* | 5 | Robertsonian | FRA7I |  |
| *M. californicus* | 6 | Robertsonian | FRA7I |  |
| *M. ochrogaster* | 7 | Tandem | FRA3D | FRA7K |
| *M. pennsylvanicus* | 9 | Robertsonian | FRA11H |  |
| *M. pennsylvanicus* | 10 | Robertsonian | FRA12E |  |
| *M. pennsylvanicus* | 13 | Robertsonian | FRA5B |  |
| *M. montanus* | 16 | Robertsonian | FRA7I | FRA2I |
| *M. montanus* | 17 | Robertsonian | FFRA2S | FRA11H |
| *M. montanus* | 21 | Robertsonian | FRA5B |  |
| *M. longicaudus* | 24 | Telomeric | FRA7I |  |
| *M. oregoni* | 26 | Telomeric | FRA2I | FRA3D |
| *M. oregoni* | 28 | Unclassified | FRA1D | FRA5A |
| *M. oregoni* | 29 | Telomeric | FRA12A |  |
| *M. oregoni* | 31 | Telomeric | FFRA2S | FRA12E |
| *M. oregoni* | 32 | Tandem | FRA16A | FRA11H |
| *M. oregoni* | 33 | Telomeric | FRA12E |  |
| *M. oregoni* | 37 | Telomeric | FRA7F | FRA11H |
| *M. oregoni* | 40 | Unclassified | FRA9E |  |

**^a^** Fragile site data from http://webs.iiitd.edu.in/raghava/humcfs/; Kumar et al. 2019

**^b^** Eight fusions overlap two fragile sites across the breakpoint

**FIGURES**

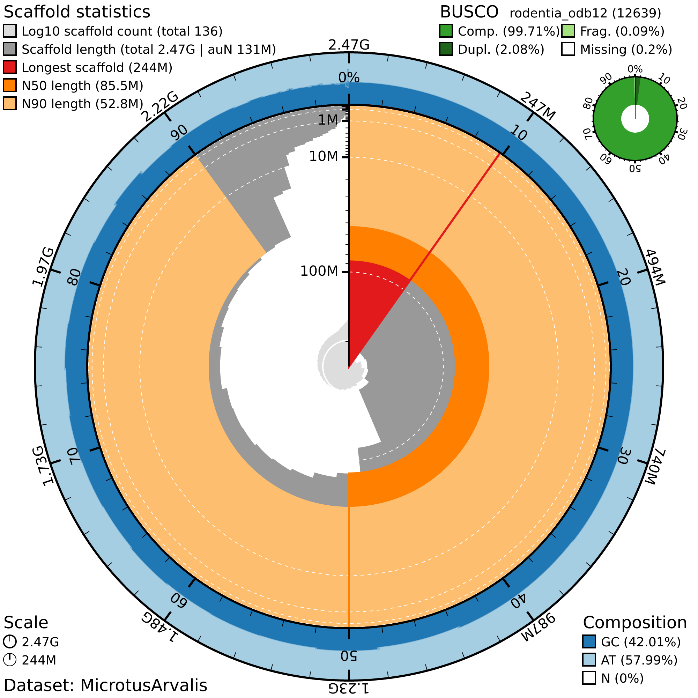

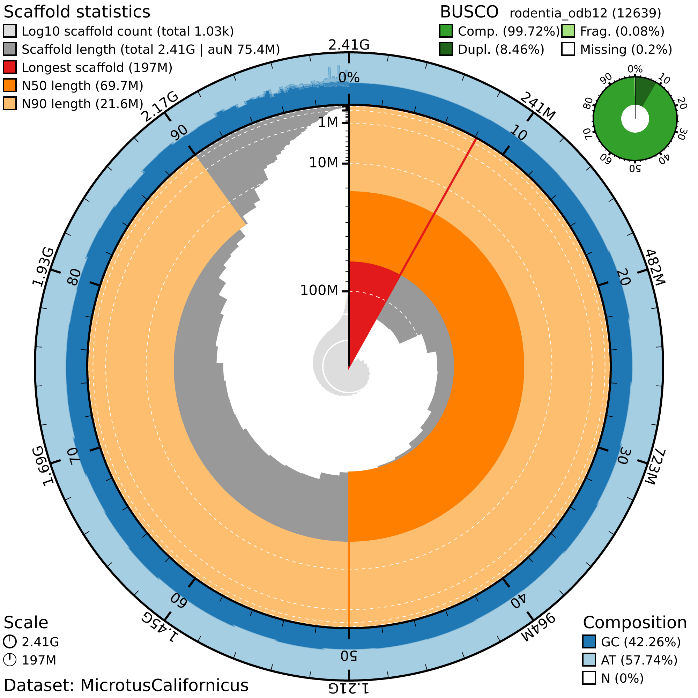

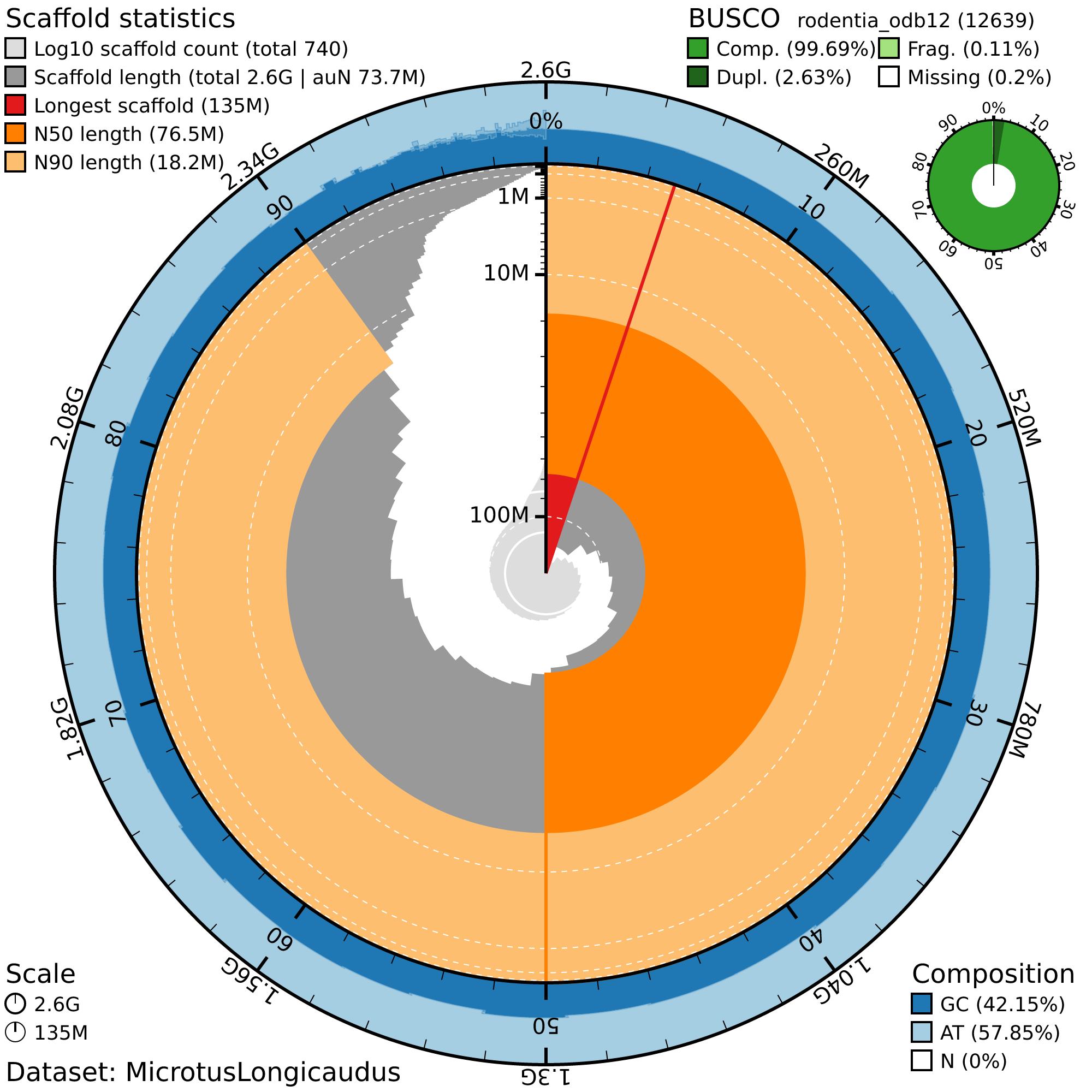

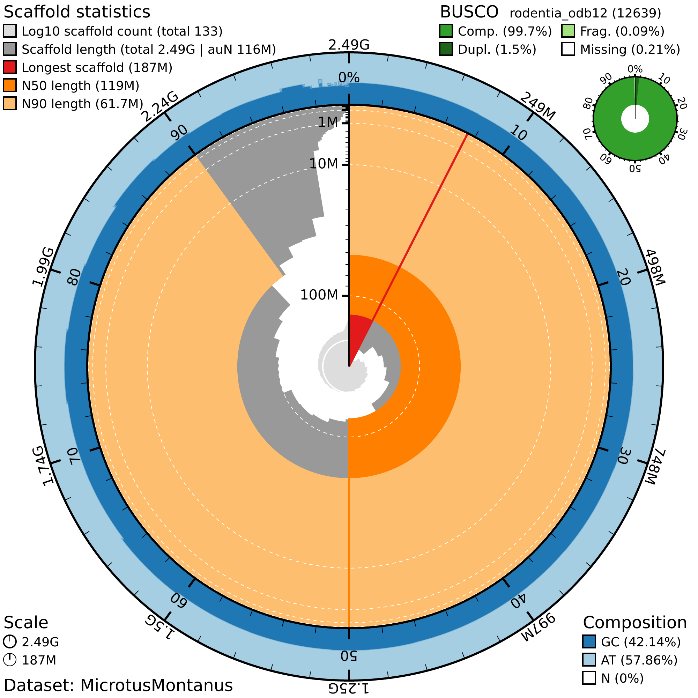

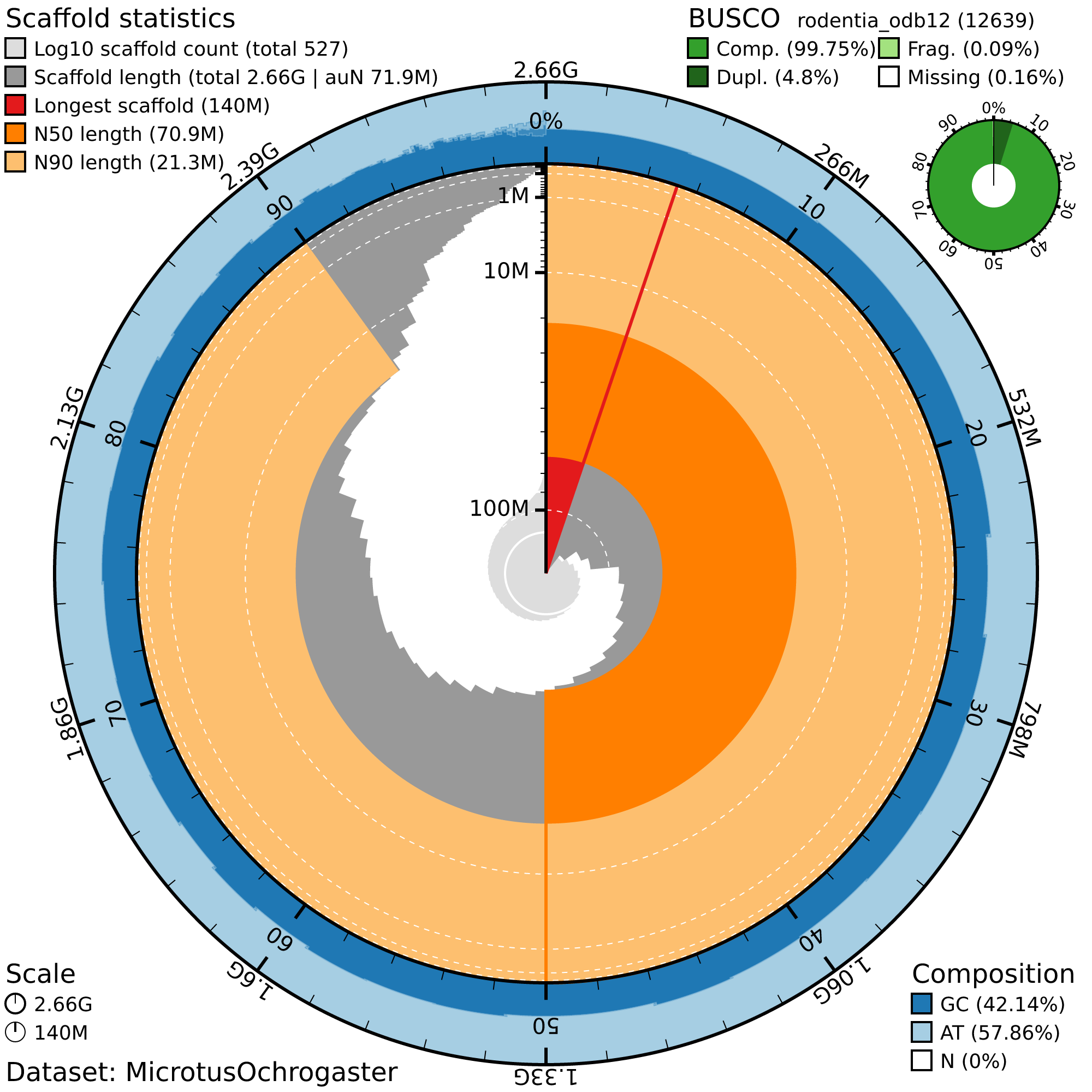

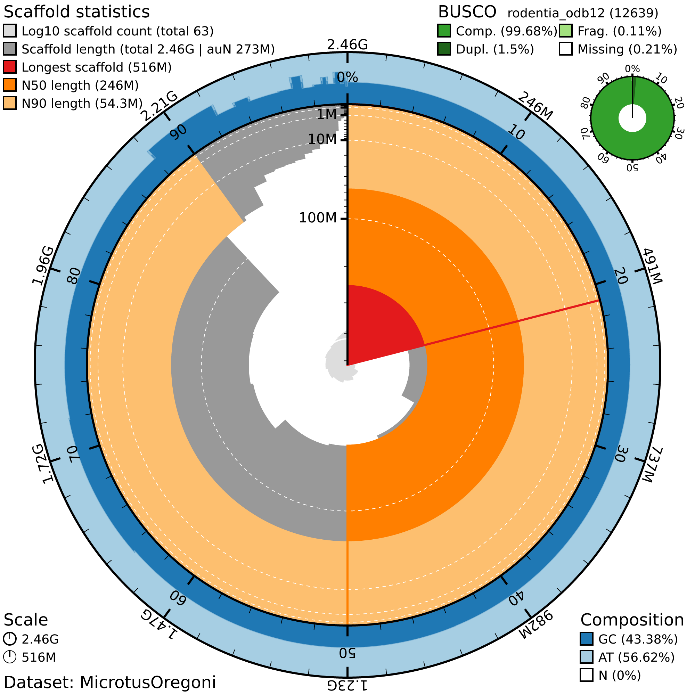

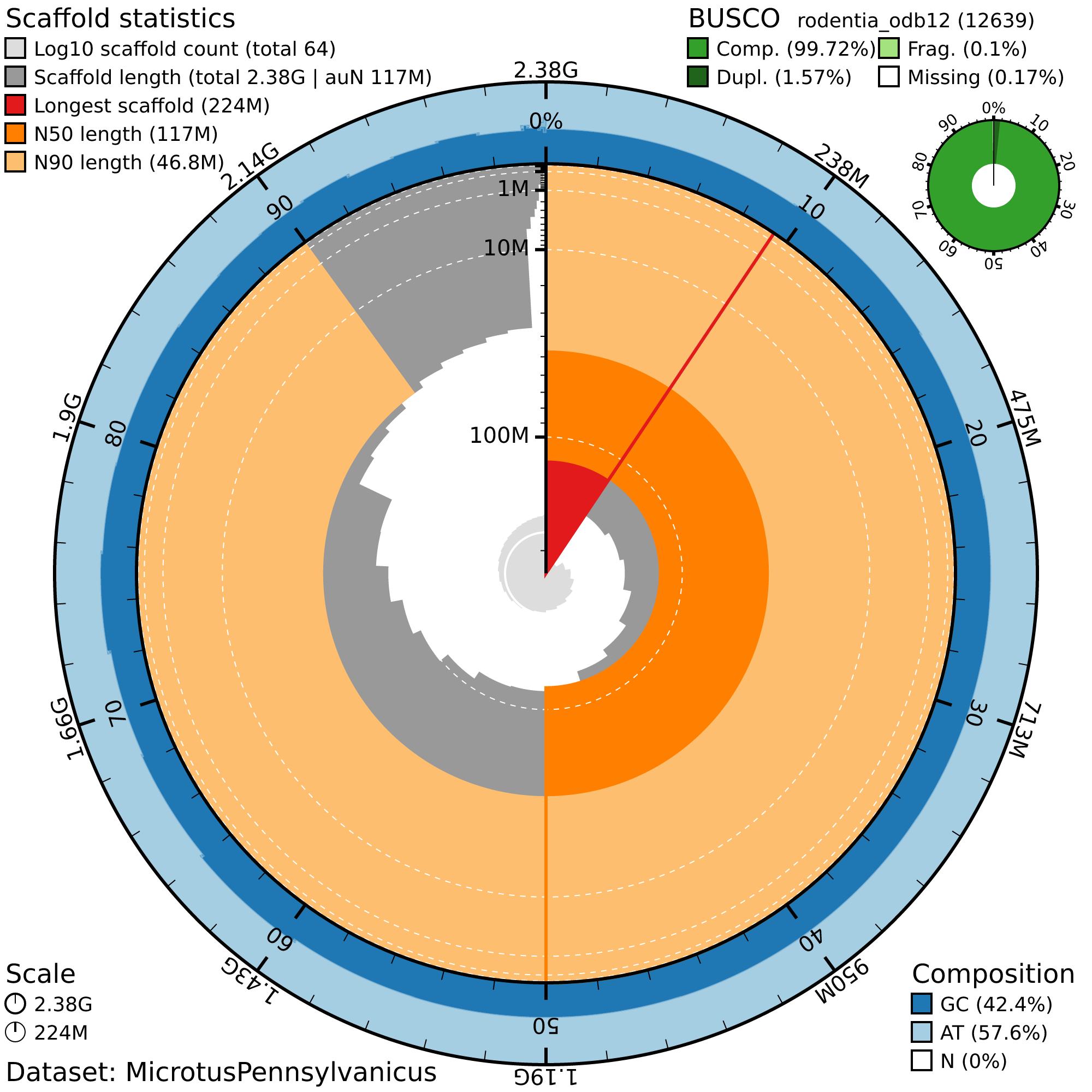

**Supp. Fig. 1: Snail plot genome assembly summaries for seven new *Microtus* assemblies.**

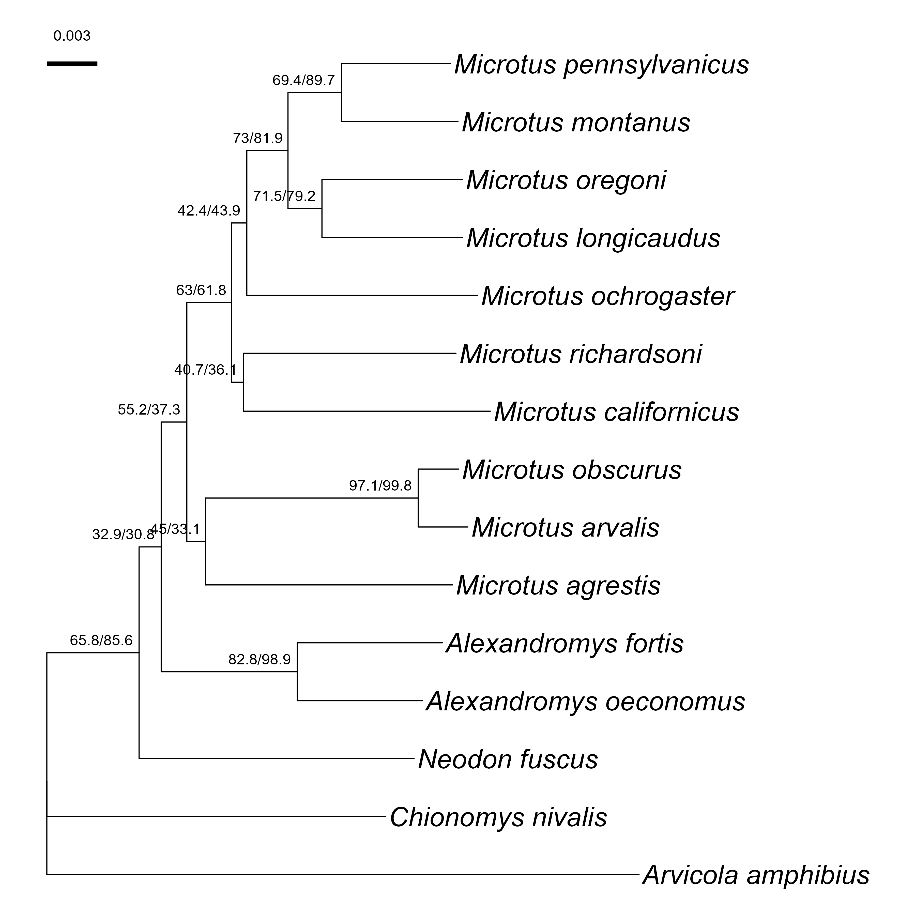

**Supp. Fig. 2: Maximum-likelihood species tree derived from UCE data.** Ultrafast-bootstrap approximation and SH-aLRT values were both 100 for every branch. Site- and gene-concordance factors are displayed for each branch.

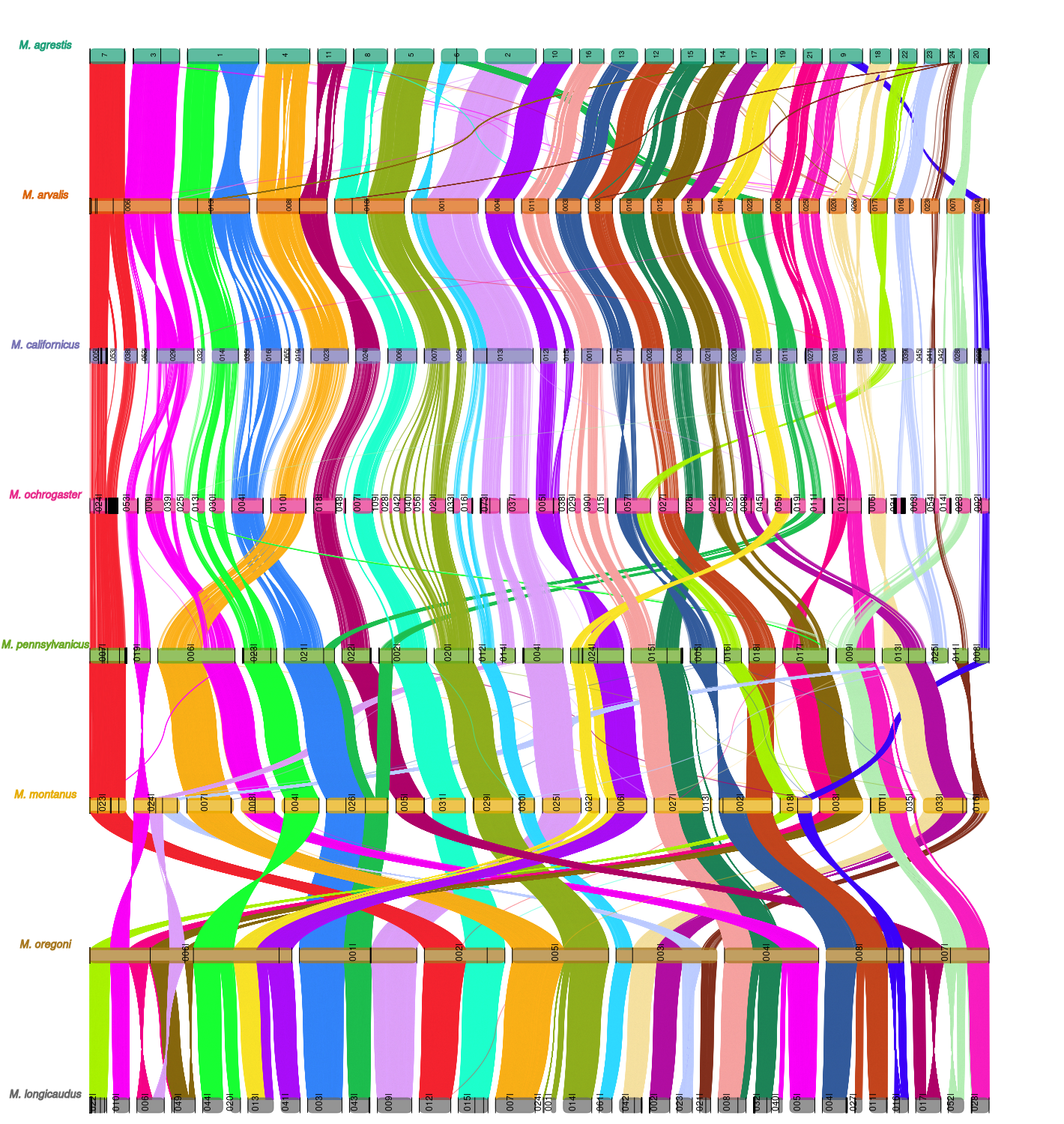

**Supp. Fig. 3: Genome synteny between eight species of Microtus voles.** In addition to the seven genomes from Figure 1, a recently published *Microtus agrestis* genome is included (GCA_987114375.1).

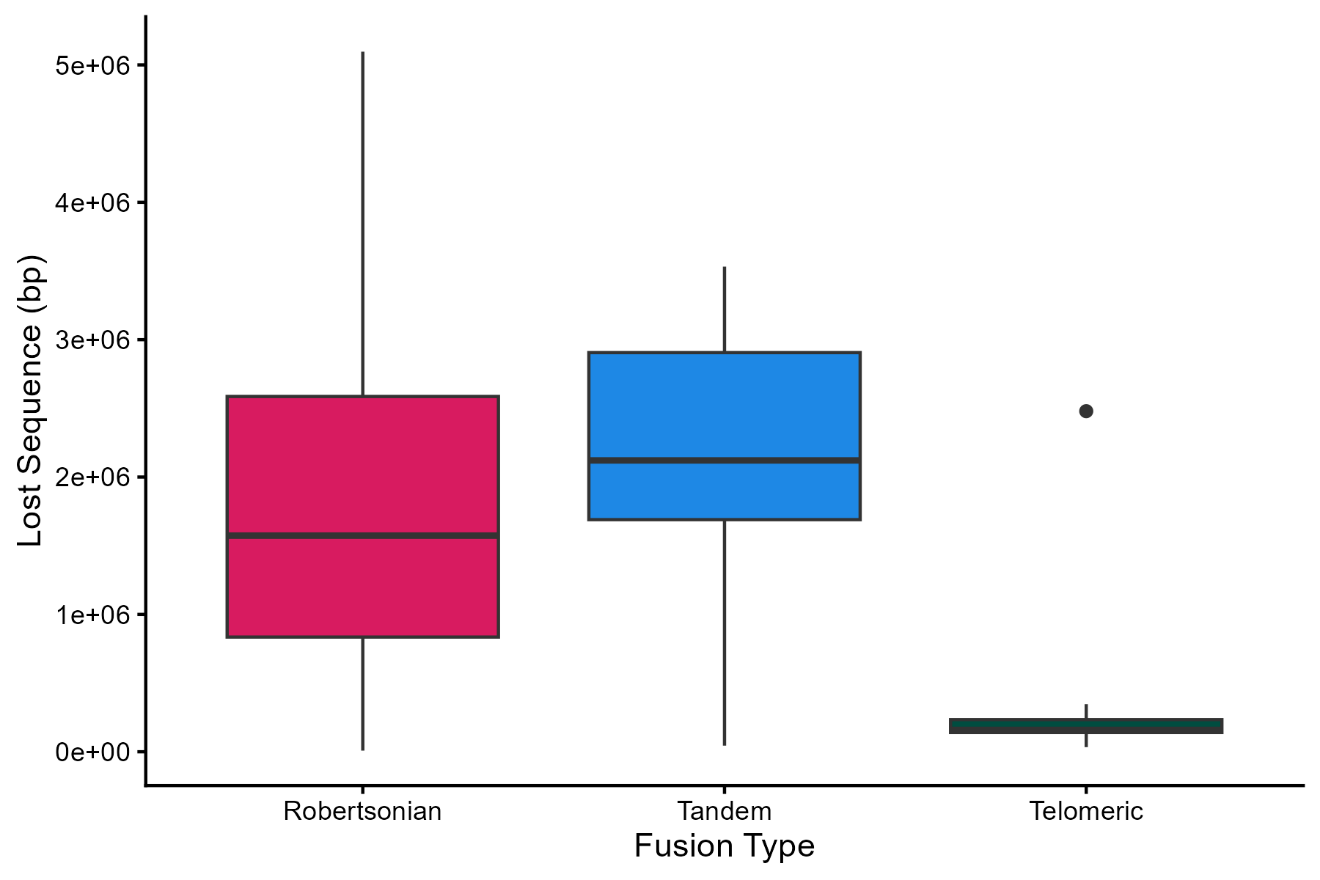

**Supp. Fig. 4: Number of base pairs missing in fusions relative to the unfused ends of syntenic chromosomes in other species.** For each of the three types of fusion that could be confidently identified, box and whisker plots show the distribution of lost sequence (bp) in each fusion.

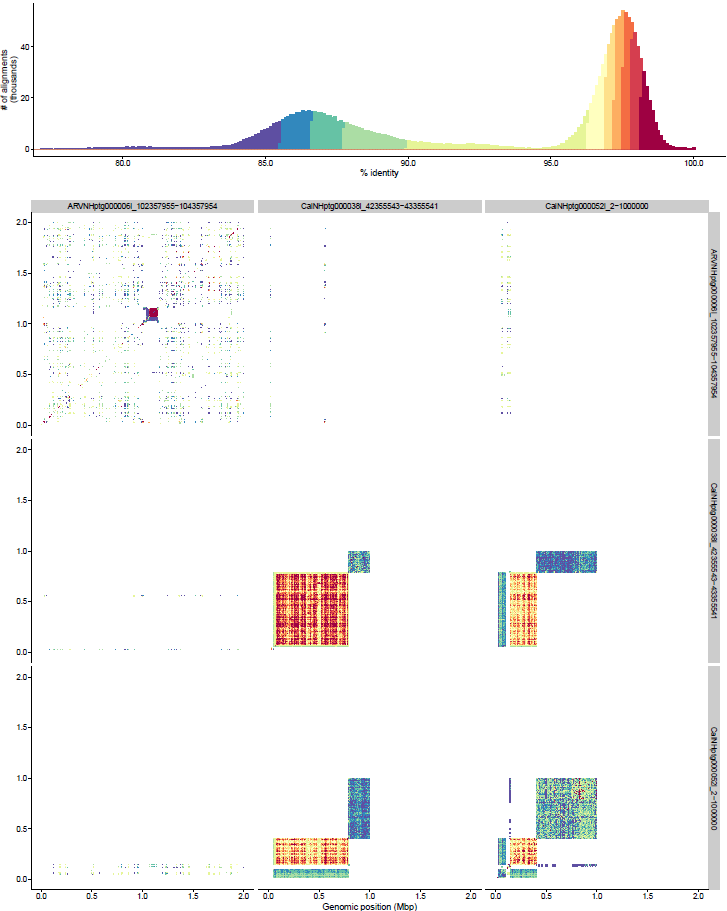

**Supp. Fig. 5: StainedGlass plot showing a fusion in *M. arvalis* (ARVNHptg000006l) against syntenic, unfused ends in *M. californicus*.** All three sequences show evidence of large repeat structures that indicate a centromere. While the two in *M. californicus* are clearly similar to one another, neither shows any similarity to the repeat structure in *M. arvalis*, suggesting rapid turnover of satellite sequence post-fusion.

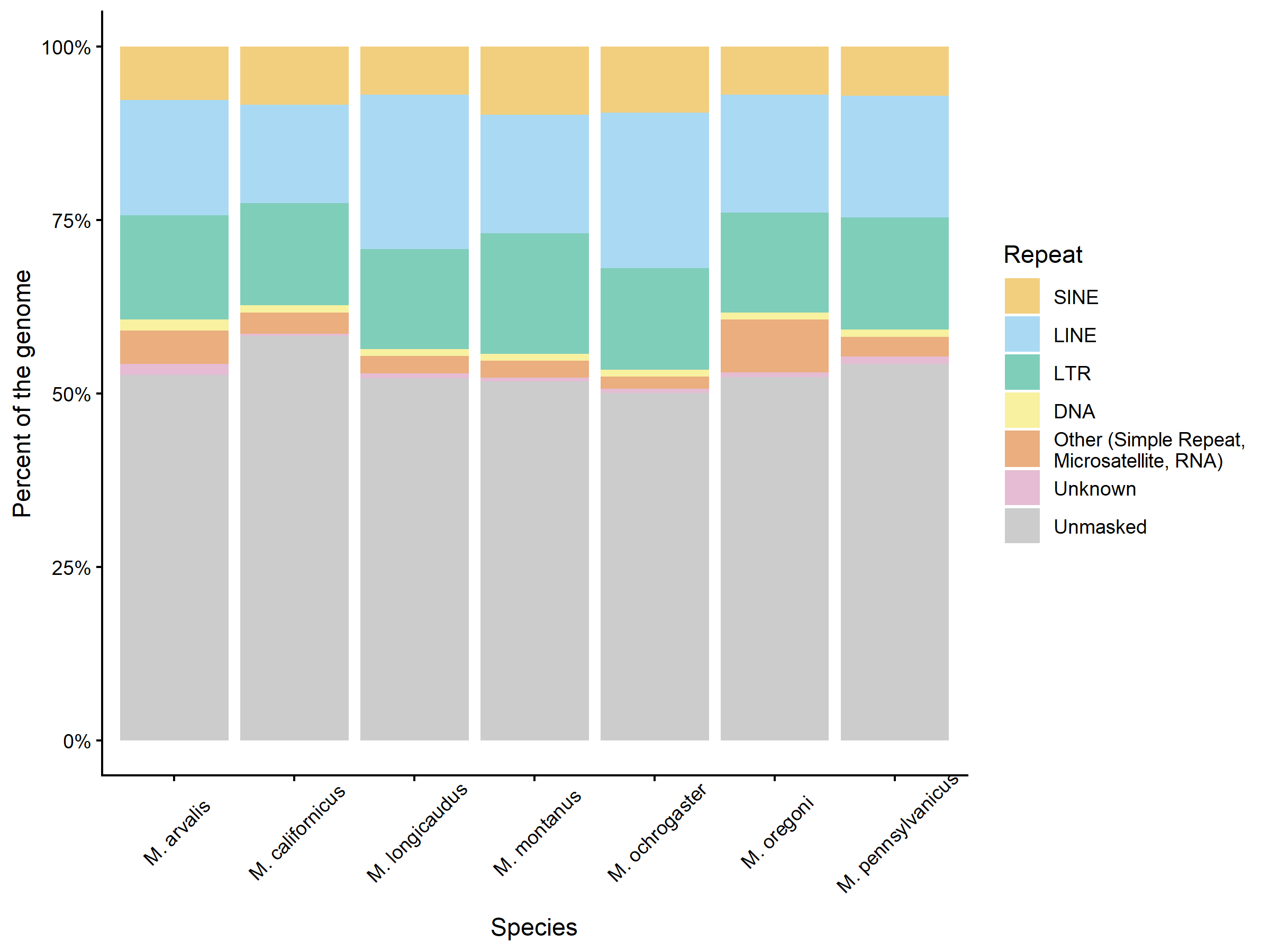

**Supp. Fig. 6: Repeat composition of *Microtus* vole genomes**

Comparisons of repeat distributions across focal *Microtus* species, based on repeat classifications from Earl Grey (v7.0.1) (Baril et al. 2024).

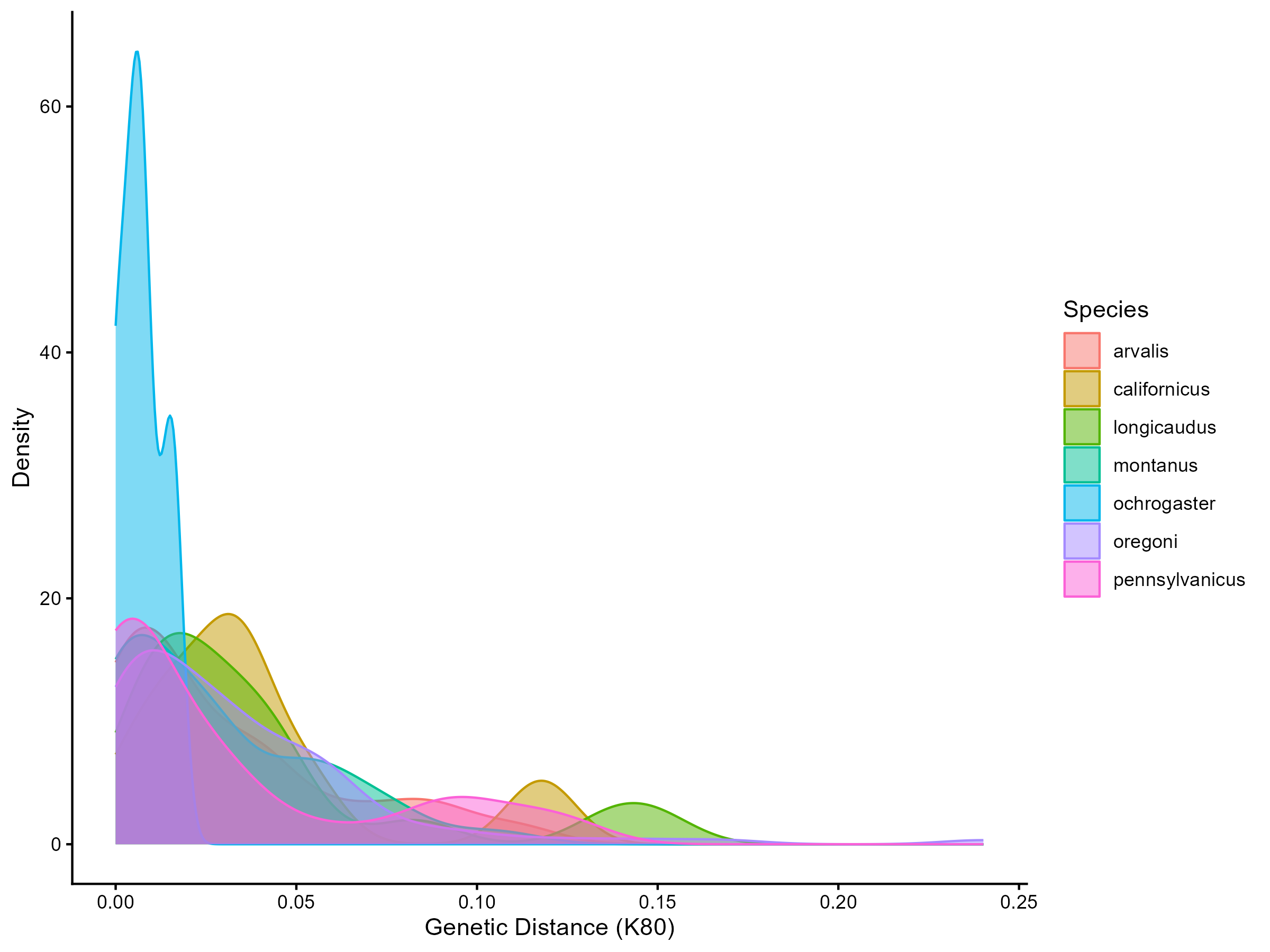

**Supp. Fig. 7: The distribution of LTR divergence across all fusion breakpoints.** Each colour represents a different species. The genetic distance (K80) between each LTR pair within 2.5 Mb of a fusion breakpoint was calculated. The genetic distance between LTR pairs is similarly low across all species.

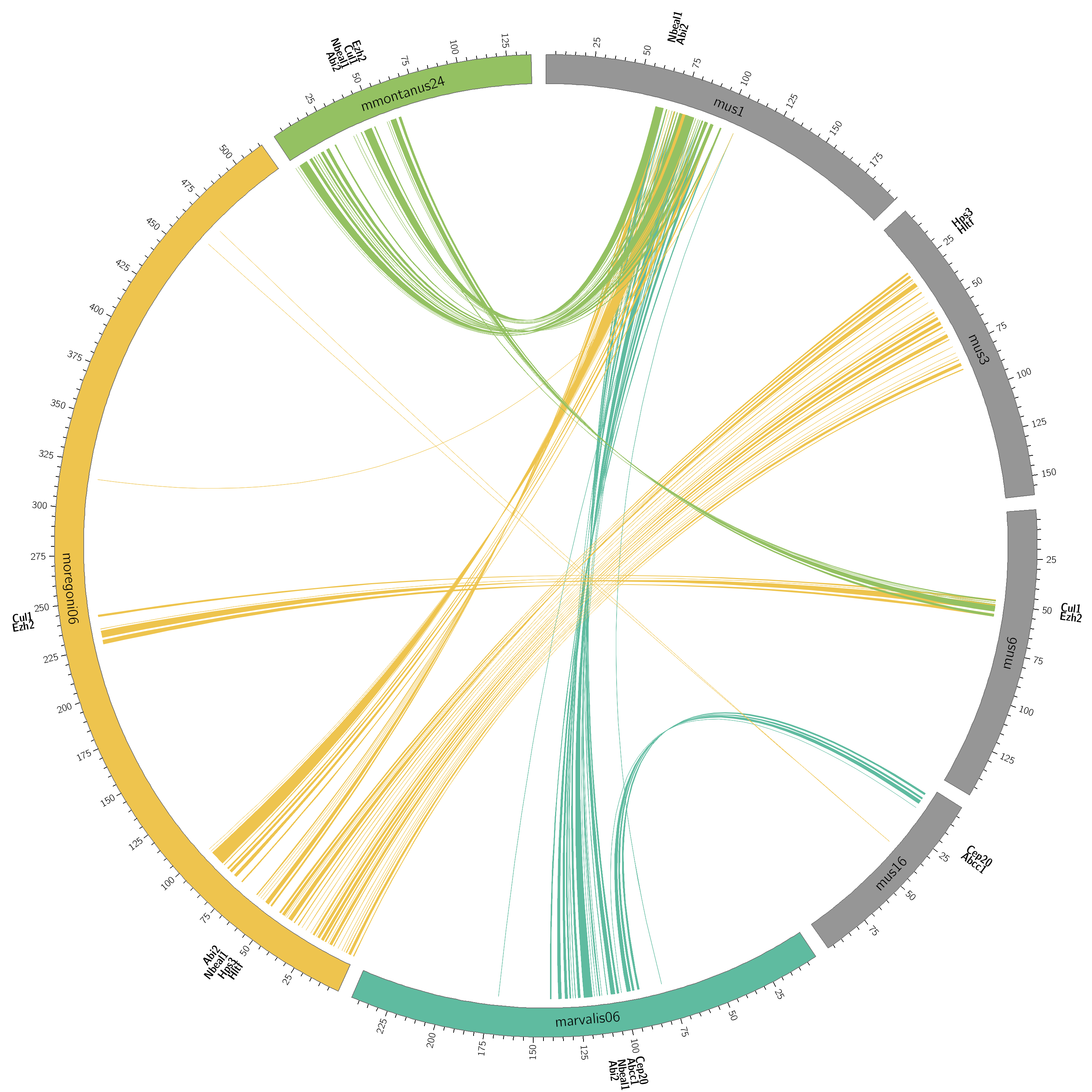

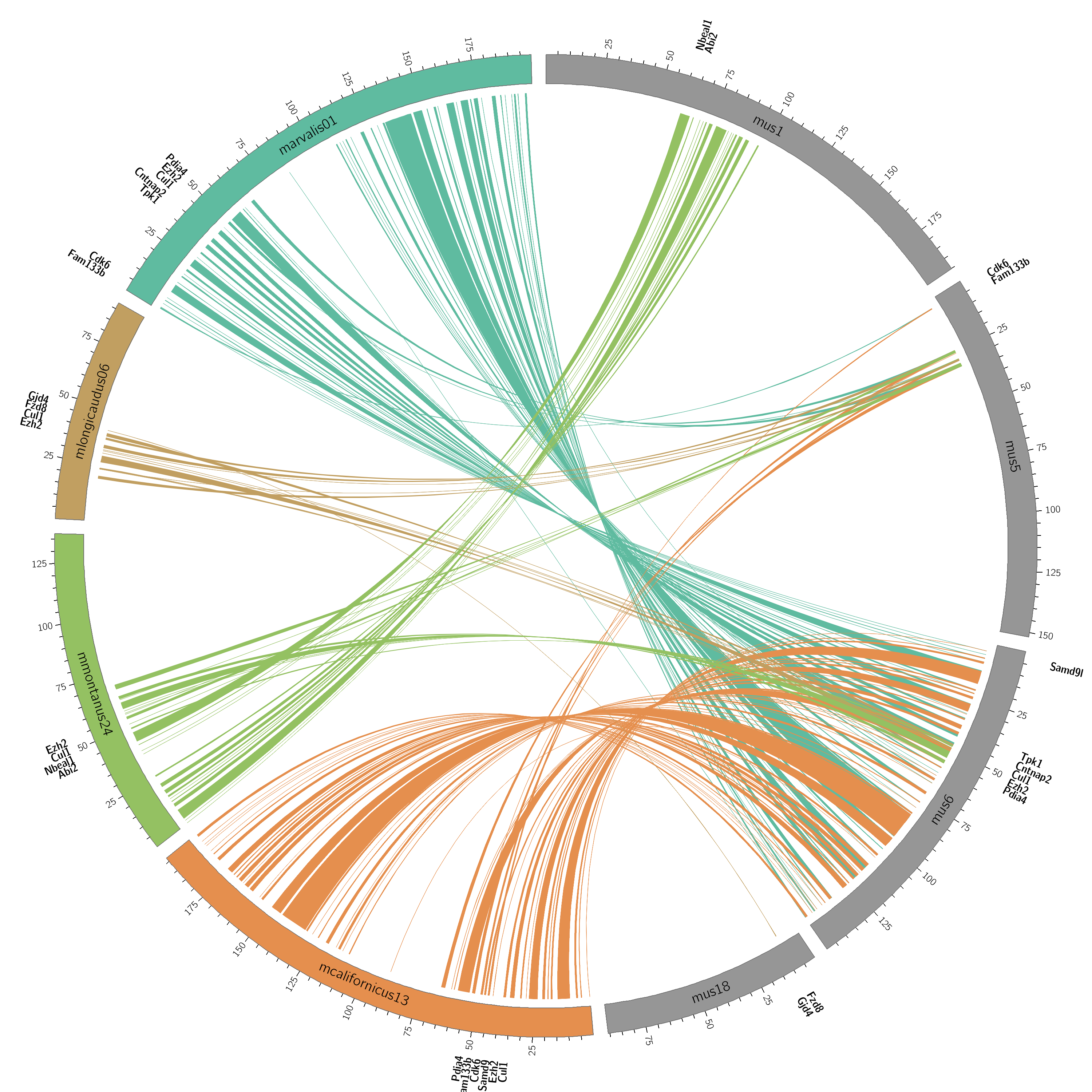

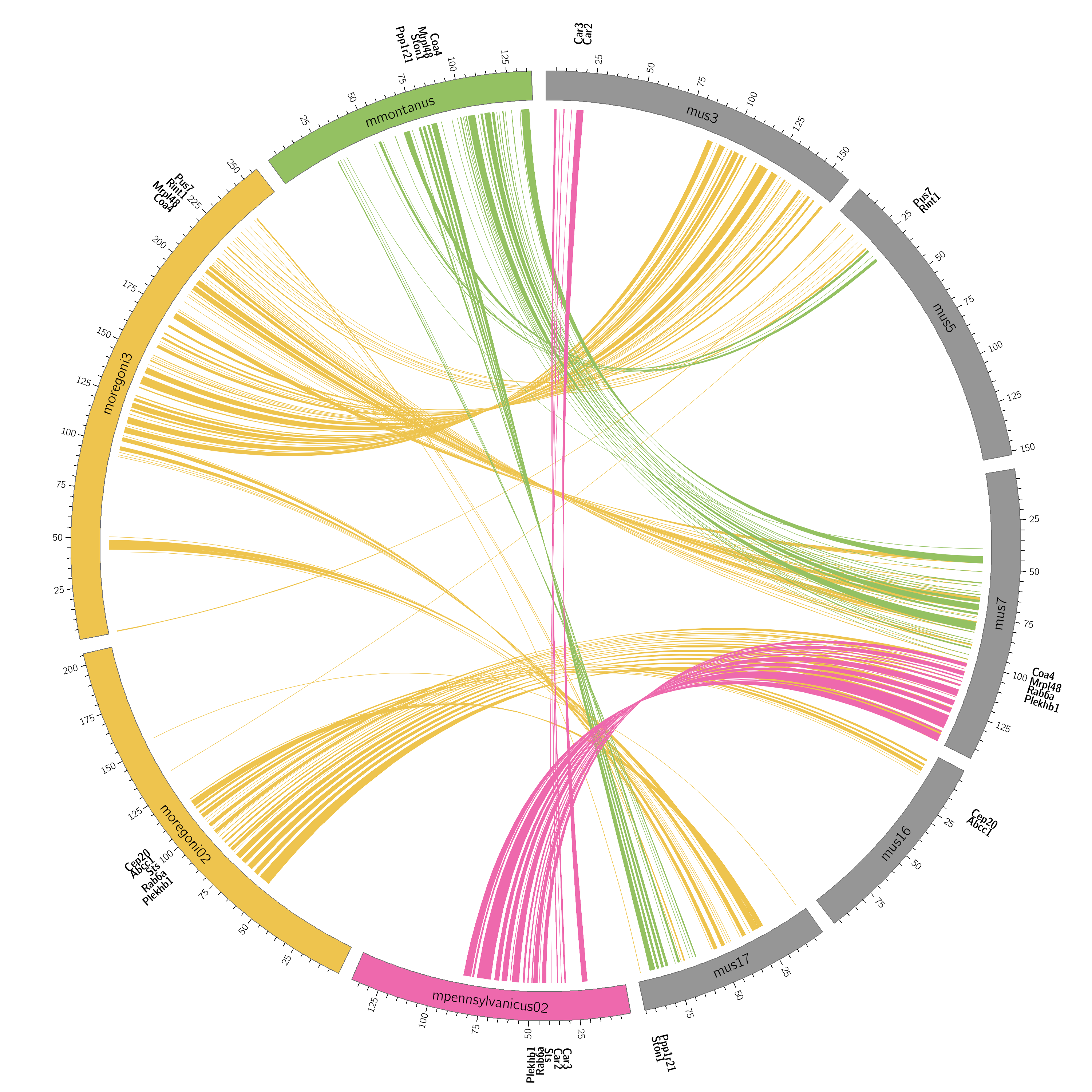

A

B

C

**Supp. Fig. 8: Circos plots highlighting conserved breakpoints on *Mus musculus* chromosomes and their involvement in independent fusions in *Microtus.*** Ribbons show synteny between house mouse (*M. musculus*) chromosomes (grey) and six *Microtus* species: *M. arvalis* (teal), *M. californicus* (orange), *M. longicaudus* (brown), *M. montanus* (green), *M. oregoni* (yellow), and *M. pennsylvanicus* (pink). Scales are in Mb. Gene names around perimeter reflect genes that flank the fusion points in *Microtus* and their syntenic positions in *M. musculus.* A) Shared breakpoint on mouse chromosome 1. B) Shared breakpoint on mouse chromosome 6. C) Two adjacent breakpoints on mouse chromosome 7.

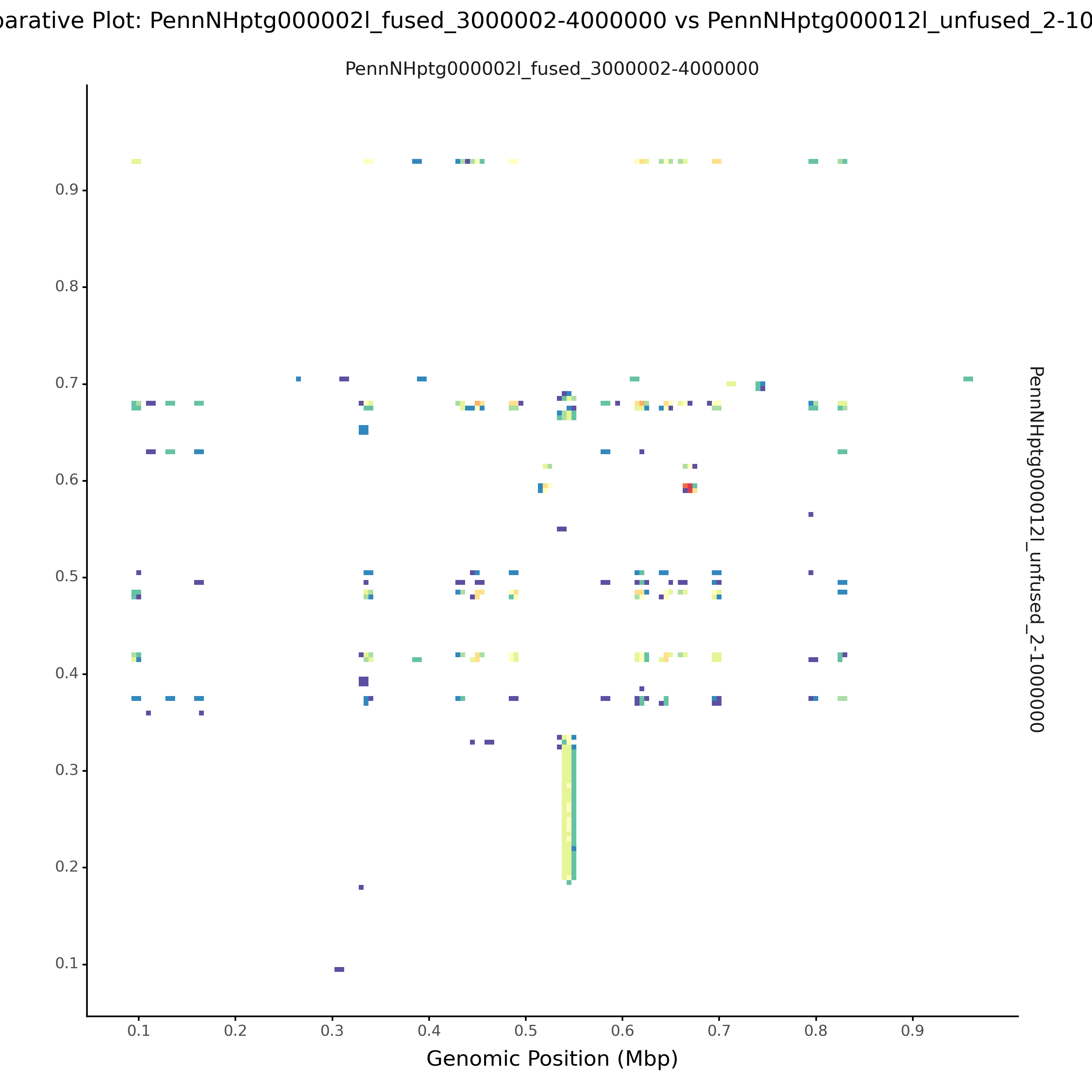

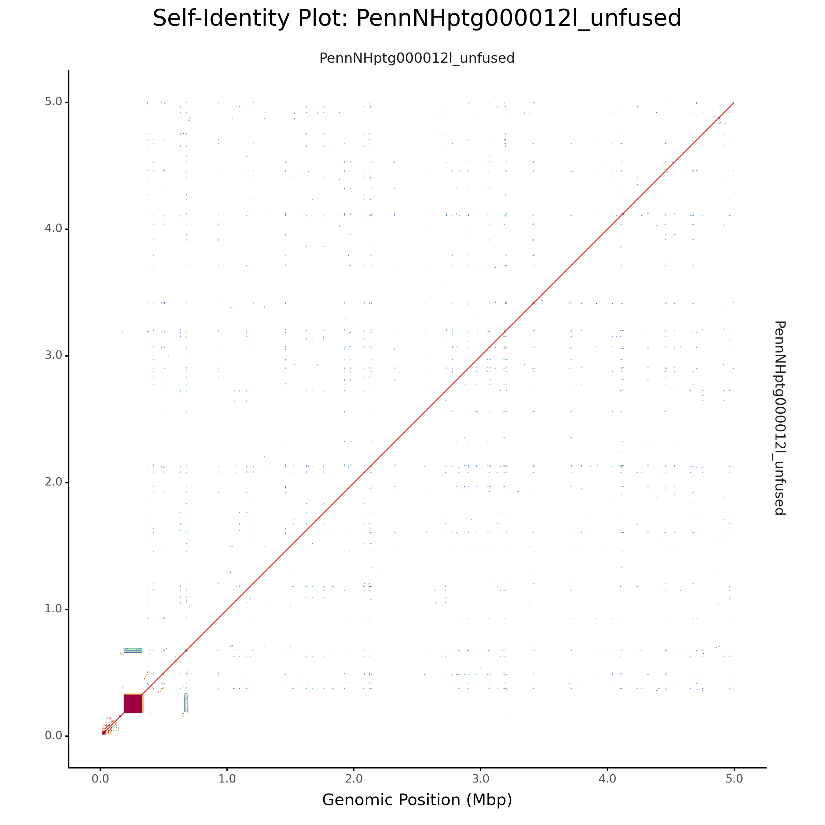

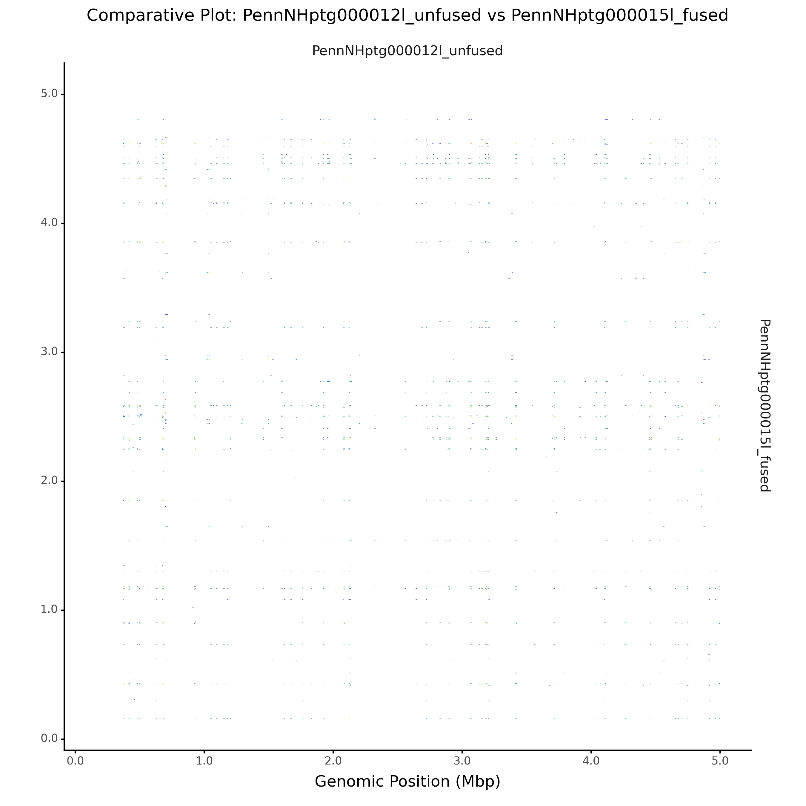

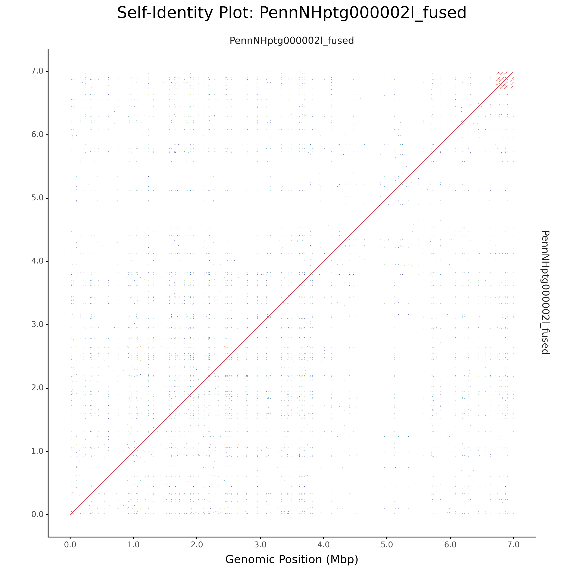

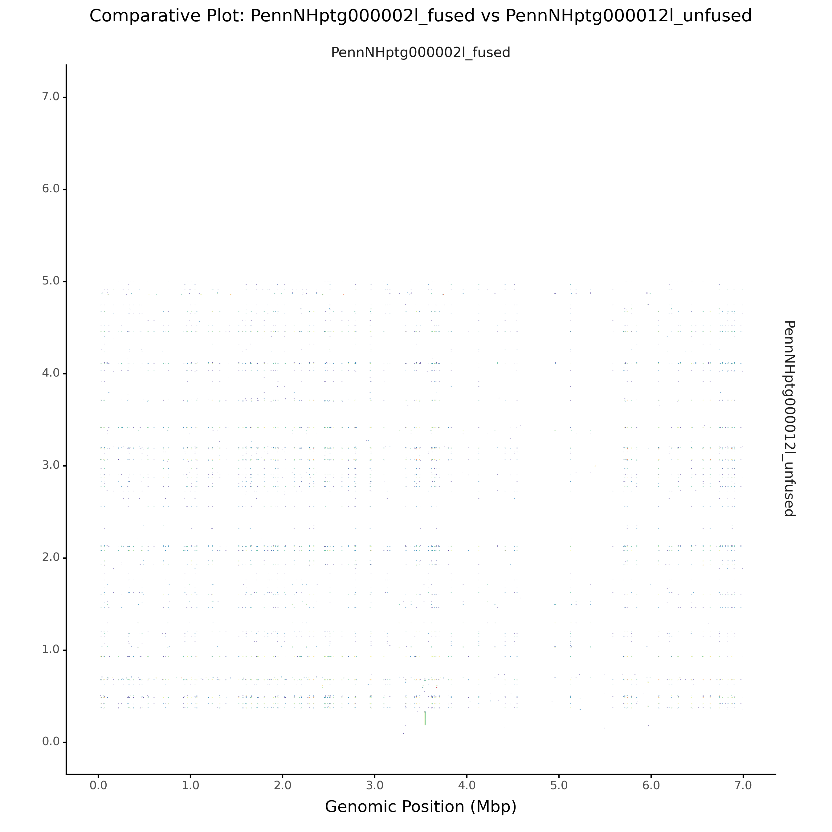

A

B

C

D

**Supp. Fig. 9: Example of a “ghost” centromere in a fusion.** Ghost centromeres were identified by comparing putative centromeres – both within fusions and from unfused ends – to other fusions using ModDotPlot with 5 kb windows. Windows with 80% sequence similarity are coloured, with purple indicating 80% and red approaching 100%. All scaffolds are from *M. pennsylvanicus*. A) A centromere at the end of scaffold 012l is indicated by a large repeat structure in a self-similarity plot*.* B) When this centromere (x axis) is plotted against a fusion on scaffold 015l (y axis), there is no evidence that the centromeric sequence is present in the fusion. C) A self-similarity plot of a fusion on scaffold 002l. There is no evidence of a large repeat structure, though there is a repeat in the top right corner of the plot. D) When the centromere from 012l (y axis) is plotted against the fusion on 002l (x axis), we see a small region that is consistent with part of the centromere, indicated by a red arrow. This was deemed to be evidence of a centromeric ghost. Inset is the same centromere ghost showing 1 Mb of sequence from each scaffold.
